# Conformational heterogeneity and sequence-specific requirements in a compact plant viral exoribonuclease-resistant RNA

**DOI:** 10.64898/2026.12.14.773012

**Authors:** Conner J. Langeberg, Morkos A. Henen, Alya N. Hussain, Nivedita Dutta, Amélie Janzam, David Gilmer, Beat Vögeli, Jeffrey S. Kieft, Quentin Vicens

**Affiliations:** Department of Biochemistry and Molecular Genetics, School of Medicine, University of Colorado Anschutz Medical Campus, Aurora, Colorado 80045, USA; Department of Biology and Biochemistry, Center for Nuclear Receptors and Cell Signaling, University of Houston, Houston, Texas 77204-5001, USA; Institut de Biologie Moléculaire des Plantes, CNRS UPR2357, Université de Strasbourg, 67000 Strasbourg, France; RNA BioScience Initiative, University of Colorado Anschutz Medical Campus, Aurora, Colorado 80045, USA

**Keywords:** Viral RNA, exoribonuclease resistance, bioinformatics, NMR

## Abstract

Exoribonuclease-resistant RNAs (xrRNAs) are compact structured elements in the RNA genomes of many viral genera that block processive 5′ to 3′ degradation by host Xrn-family exoribonucleases, thereby generating stable subgenomic RNAs with important roles during infection. Class 4 xrRNAs, identified in plant-infecting viruses, are particularly notable because of their small size and lack of an experimentally established pseudoknot or ring-like topology, essential features in all other xrRNA classes. Here, we used iterative bioinformatic searches, biochemical assays, chemical probing, mutational analysis, and NMR spectroscopy to determine the phylogenetic distribution and structural requirements of Class 4 xrRNAs. Our searches identified additional candidate Class 4 xrRNAs and supported a conserved secondary-structure model. Tested examples blocked Xrn4 in vitro; compensatory mutations supported pairing in the downstream stem but could not resolve interactions in the conserved 5′ region; systematic 3′ truncations defined the minimal resistant element in beet necrotic yellow vein virus; and fragment analysis mapped the Xrn4 stop site. SHAPE probing identified protected regions not explained by a previously proposed two-stem model, instead supporting an alternative fold. NMR analysis of the Lamium mild mosaic virus xrRNA supported a three-stem conformation, revealed additional long-range contacts, and indicated conformational heterogeneity centered on P2. Together, these results define the currently supported functional and structural features of Class 4 xrRNAs and provide a framework for future high-resolution studies of their resistant fold and biological function.

## INTRODUCTION

The small size of viral RNA genomes obliges them to evolve strategies that embed information in novel and compact ways beyond protein-coding capacity. This is commonly accomplished through functional RNA structures within both coding and noncoding regions, particularly the 5′ and 3′ untranslated regions (UTRs) (Liu et al. 2009; Newburn and White 2015). These structures can function as negative-strand synthesis promoters, cis-acting translational enhancers, internal ribosome entry sites, or elements that confound host RNA degradation pathways (Liu et al. 2009; Newburn and White 2015; Vicens and Kieft 2021). Common to these elements is the use of complex tertiary folds that produce biological phenotypes, often through interactions with host or viral proteins (Liu et al. 2009; Newburn and White 2015). An in-depth understanding of these structures is therefore essential for defining their roles during infection and the cellular processes they hijack or perturb.

Eukaryotic cells have developed a number of responses that target viral RNAs during infection (Moon and Wilusz 2013). A major cytoplasmic RNA-turnover pathway is 5′ to 3′ decay, in which decapping exposes RNA substrates to 5′ to 3′ exoribonuclease 1 (Xrn1) for processive degradation (Nagarajan et al. 2013). During infection, these enzymes degrade viral RNAs and act as antiviral restriction factors, although their effects are virus- and context-dependent (Moon and Wilusz 2013; Burgess and Mohr 2015). In response, viruses have evolved strategies not only to subvert this activity but also to take advantage of processive 5′ to 3′ degradation (Moon et al. 2012; Moon and Wilusz 2013; Flobinus et al. 2016). A number of viruses contain nuclease-resistant folds in their RNA genomes that block degradation by the major host exoribonuclease Xrn1. These elements are termed exoribonuclease-resistant RNAs (xrRNAs) (Pijlman et al. 2008; Chapman et al. 2014a; Vicens and Kieft 2021).

These xrRNAs produce subgenomic RNAs (sgRNAs) by blocking processive 5′ to 3′ degradation of viral genomic RNA, primarily by conserved eukaryotic Xrn-family exoribonucleases (Pijlman et al. 2008; Moon et al. 2012; Chapman et al. 2014a; Steckelberg et al. 2018b; Flobinus et al. 2018; Langeberg et al. 2025). Notably, these elements do not require host or viral protein factors to block exonuclease-mediated degradation; resistance arises from the tertiary fold of the RNA itself (Pijlman et al. 2008; Chapman et al. 2014a; Akiyama et al. 2016; MacFadden et al. 2018). First described in members of the flavivirus supergroup, xrRNAs have since been identified in diverse lineages of positive-sense single-stranded RNA viruses (Pijlman et al. 2008; Steckelberg et al. 2018b; Szucs et al. 2020; Gezelle et al. 2025). Previously described xrRNA classes use conserved tertiary interactions to form a ring-like structure that encircles the 5′ end of the element (Chapman et al. 2014b; Akiyama et al. 2016; MacFadden et al. 2018; Steckelberg et al. 2018a, 2020; Jones et al. 2021; Langeberg et al. 2025; Gezelle et al. 2025). This complex fold halts the host exoribonuclease and liberates a stable sgRNA (Chapman et al. 2014b; Akiyama et al. 2016; MacFadden et al. 2018; Steckelberg et al. 2018a; Langeberg et al. 2025). These sgRNAs can then participate in infection-critical roles.

The best-studied examples of sgRNAs are subgenomic flavivirus RNAs (sfRNAs), which affect cytopathicity and pathogenicity, disrupt host immune responses, subvert RNA interference, and dysregulate host mRNA decay through RNA-protein and RNA-RNA interactions (Pijlman et al. 2008; Moon et al. 2012; Schnettler et al. 2012; Manokaran et al. 2015). Mutations that disrupt flaviviral xrRNAs are sufficient to reduce pathogenicity, underscoring their importance during infection (Pijlman et al. 2008; Chapman et al. 2014a). For notation, xrRNAs are grouped into structural classes on the basis of their folds and the viral lineages in which they occur. Classes 1a, 1b, and 2 comprise the multi-pseudoknotted, ring-like folds of flaviviral xrRNAs (Akiyama et al. 2016; Jones et al. 2021; Langeberg et al. 2025). The plant-infecting Class 3 xrRNAs adopt a distinct secondary structure but fold into the same ring-like motif seen in the flaviviral examples (Gezelle et al. 2025). Class 4 comprises the compact coremin-containing elements of plant-infecting viruses described below (Dilweg et al. 2019; Vicens and Kieft 2021).

Recently, a novel class of xrRNA was identified in plant-infecting viruses from the Benyviridae lineage. Although an sgRNA species had long been observed in these viruses, its mechanism of production was unknown, and it was proposed to arise by post-transcriptional cleavage (Peltier et al. 2012; Flobinus et al. 2018). Subsequent work showed that these sgRNAs result from processive degradation of viral genomic RNA by Xrn4, the functional cytoplasmic counterpart of Xrn1 in plants (Flobinus et al. 2018). Prior mutational work proposed a fold where two short hairpins flank a highly conserved unpaired sequence of approximately 10 nucleotides (Peltier et al. 2012). The 5′-proximal hairpin was highly conserved, although some base-pair substitutions retained Xrn1 resistance (Dilweg et al. 2019). The intervening sequence was similarly highly sensitive to mutation. Subsequent work identified additional coremin-like xrRNAs with variation in the 5′-proximal loop and demonstrated inhibition of ribosomal scanning in vitro (Dilweg et al. 2023b). These elements are especially interesting because of their small size and their lack of apparent sequence or structural similarity to other xrRNA classes, including the absence of the pseudoknot found in all other structurally characterized xrRNAs (Chapman et al. 2014b; Akiyama et al. 2016; MacFadden et al. 2018; Steckelberg et al. 2018a, 2020; Jones et al. 2021; Langeberg et al. 2025; Gezelle et al. 2025).

To further define its sequence and structural requirements, we characterized this class bioinformatically and biochemically. Starting with previously reported examples, we performed sequence alignments and iterative bioinformatic searches to identify additional candidates. We then used *in vitro* degradation assays to validate representative candidates and refine the alignment and covariation model. Because the class is highly conserved and therefore contains limited covariation (Fig. 1B; Supplemental File S4), we then used mutagenesis and in vitro degradation assays to test the secondary-structure model and to define the minimal resistant element and Xrn4 stop site, followed by chemical probing and nuclear magnetic resonance (NMR) spectroscopy to examine base pairing within the fold. Together, these data support a highly conserved class of xrRNAs with sequence-specific requirements that extend beyond base pairing, and a conserved element that samples more than one conformation in solution (Figs. 1–6; Supplemental File S4). This work expands the known diversity of xrRNAs and provides a foundation for identifying additional examples and determining how Class 4 xrRNAs block Xrn-family exoribonucleases.

**Figure 1.**
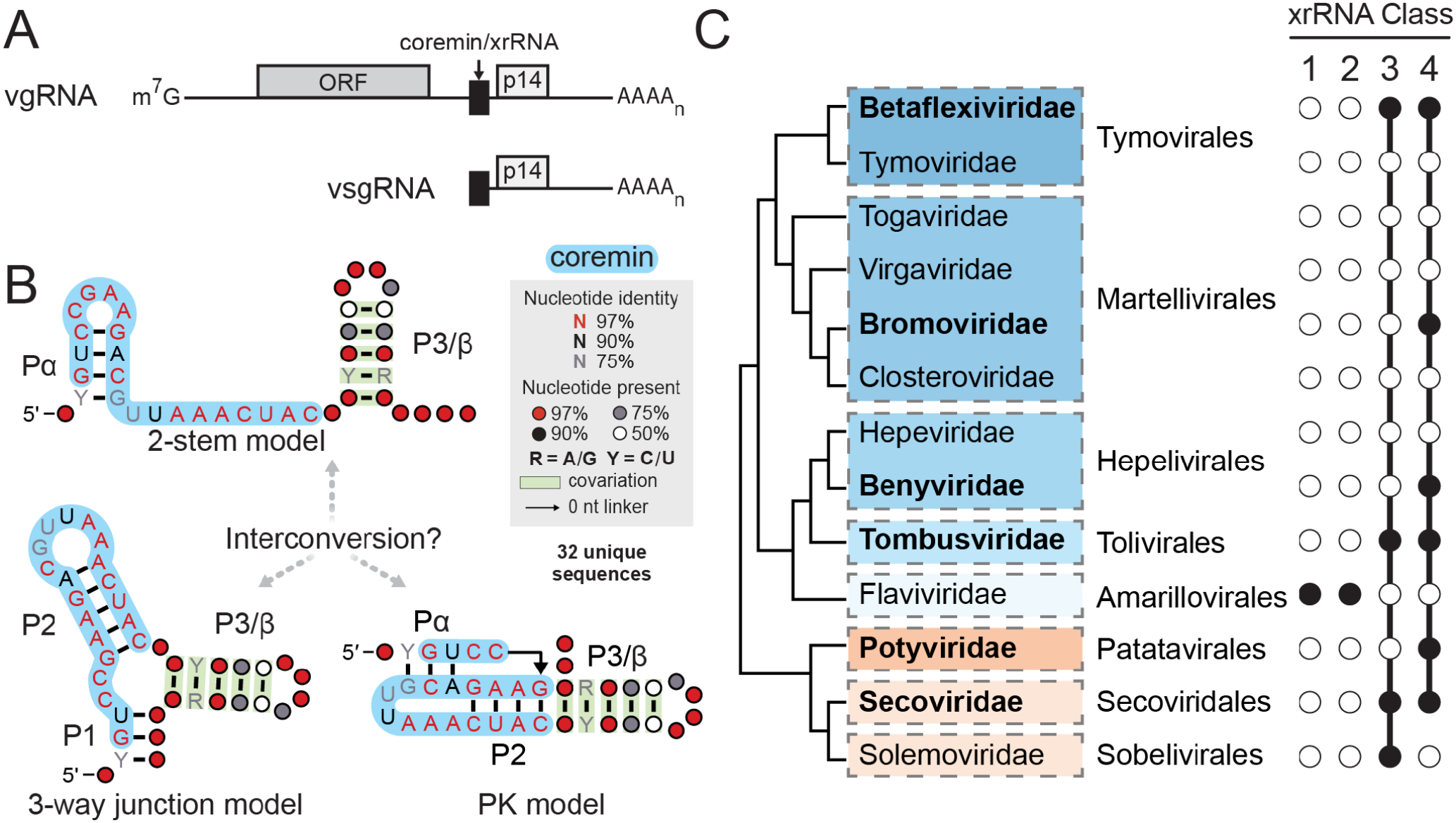
Class 4 xrRNA distribution and structural features. **A)** Cartoon schematic of BNYVV viral genomic RNA and viral subgenomic RNA produced by incomplete degradation by Xrn4. **B)** Sequence conservation and R-scape covariation support mapped onto three proposed Class 4 xrRNA secondary-structure models: two-stem, three-way junction, and pseudoknotted (PK). Blue highlighting identifies the coremin motif, and green shading indicates base pairs with significant covariation (E < 0.05). Dashed double-headed arrows indicate hypothesized interconversion between folds. **C)** Overview of the phylogenetic distribution of xrRNA classes across RNA virus lineages. Families containing Class 4 xrRNAs are in bold, and xrRNA occurrence is shown as indicated by blackened circles.

**Figure 2.**
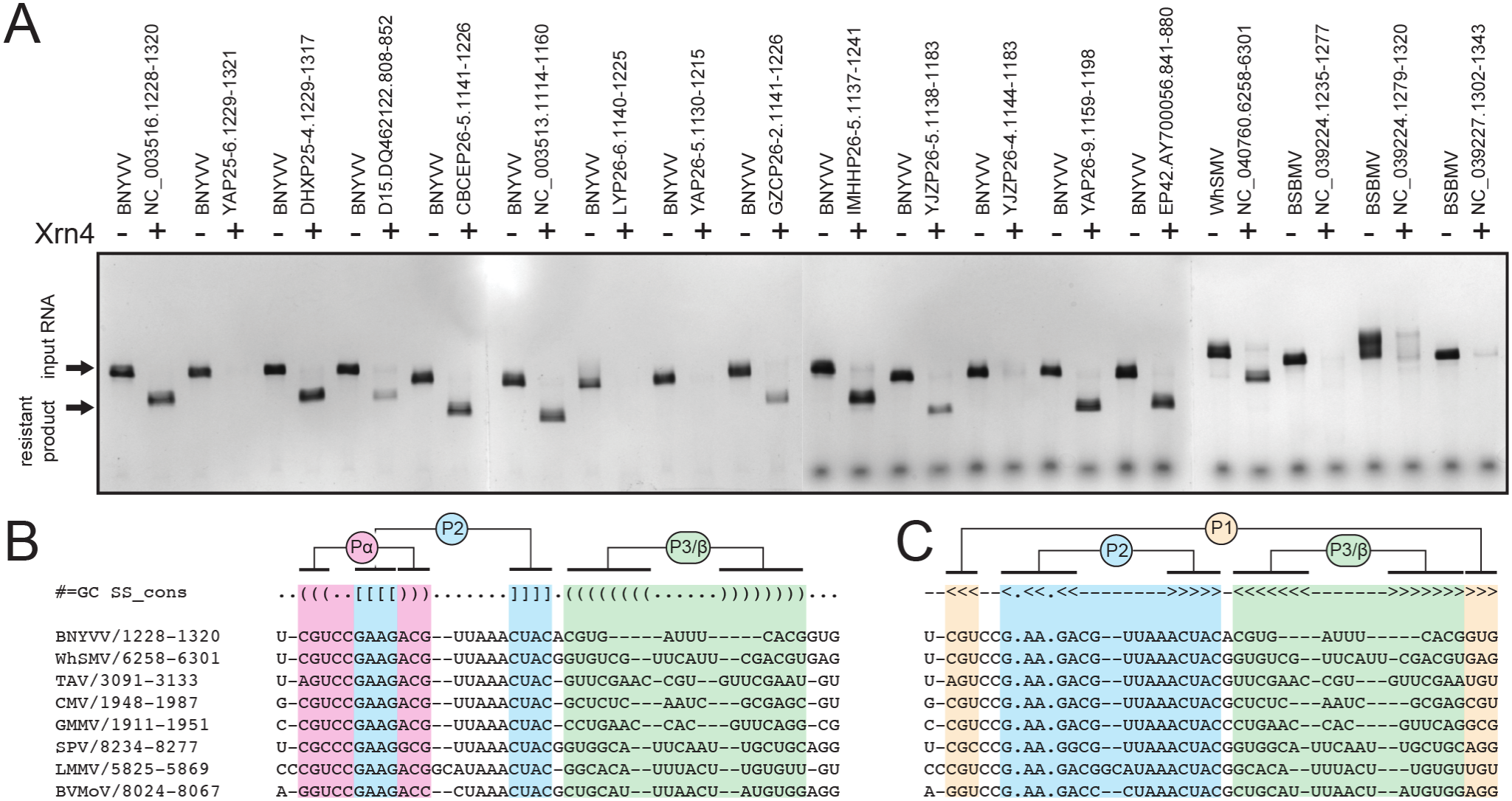
*In vitro* experimental determination of putative Class 4 xrRNA Xrn4 resistance. **A)** Assayed wild-type putative Class 4 xrRNAs identified in the bioinformatic searches. Input RNAs and resistant products are indicated. Lanes were resolved on multiple gels run in parallel and imaged together**. B and C)** Excerpts of Class 4 xrRNA alignment for the pseudoknot (PK; left) and three-way junction (right) models, respectively. A single xrRNA from a representative isolate of each virus is shown.

**Figure 3.**
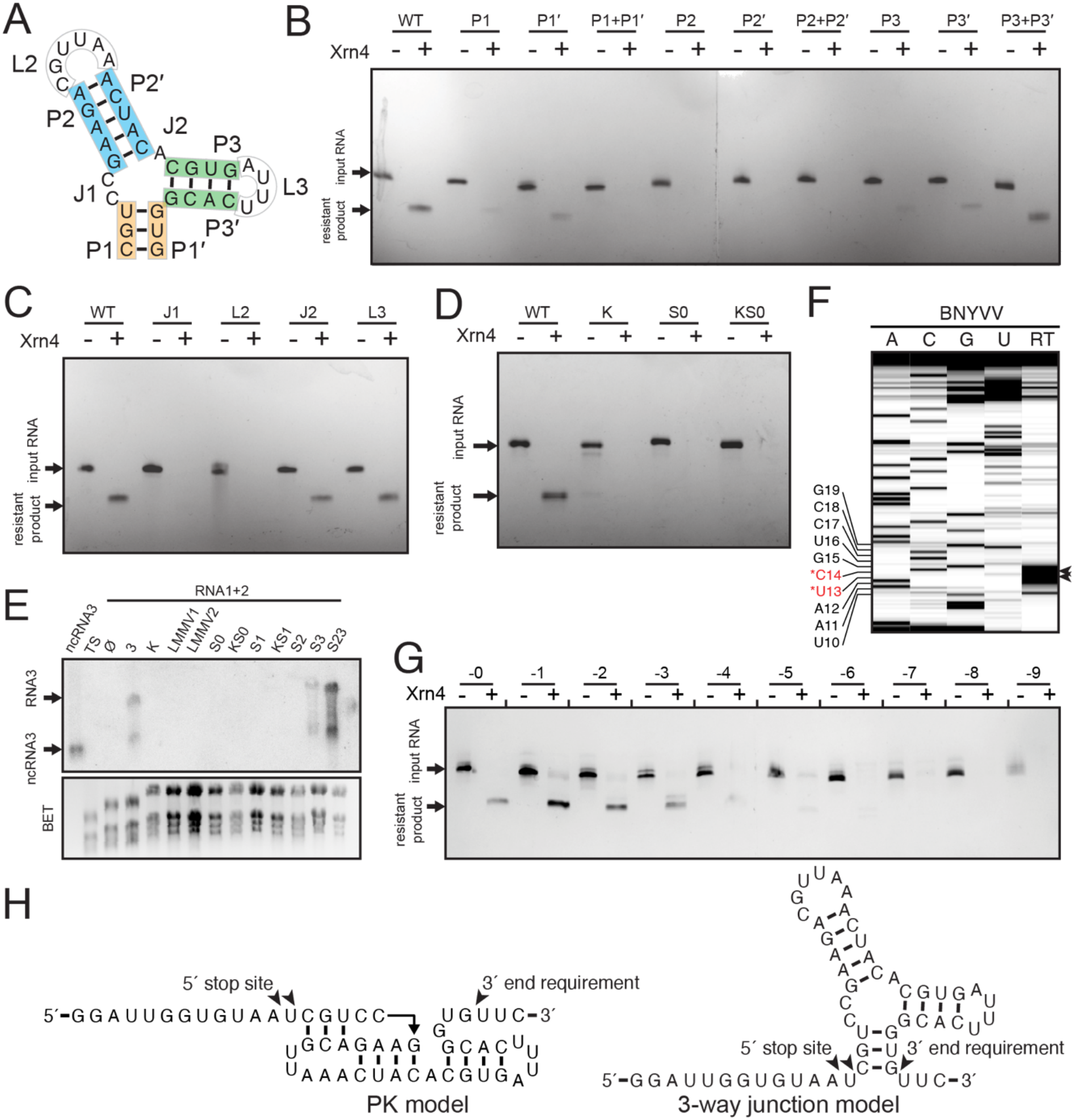
Mutational support of the proposed secondary structure and mapping the minimal Xrn4-resistant Class 4 xrRNA. **A)** Cartoon schematic of tested mutations of the BNYVV xrRNA. Shaded regions indicate the sites of substitutions in stems, junctions, and loops. **B)** Xrn4 challenges of single-strand stem substitutions and paired compensatory substitutions. **C)** Xrn4 challenges of junction and loop substitutions. Input RNAs and resistant products are indicated in all gels. **D)** Xrn4 challenges of the BNYVV K, S0, and KS0 coremin mutants. **E)** Northern blot of BNYVV xrRNA mutants assayed in whole-plant infections. Total RNA was analyzed using a probe against the region 3′ to the xrRNA motif. Ethidium bromide staining (BET) is shown as the loading control. **F)** Capillary electrophoresis fragment analysis of the 5′ Xrn4 stop site in BNYVV. Stop site nucleotides are indicated in red and starred. **G)** Terminal 3′ truncation experiment, walking back the 3′ terminus at single-nucleotide resolution. **H)** 5′ stop site and 3′ end requirement mapped onto the PK and three-way junction models of the BNYVV xrRNA.

**Figure 4.**
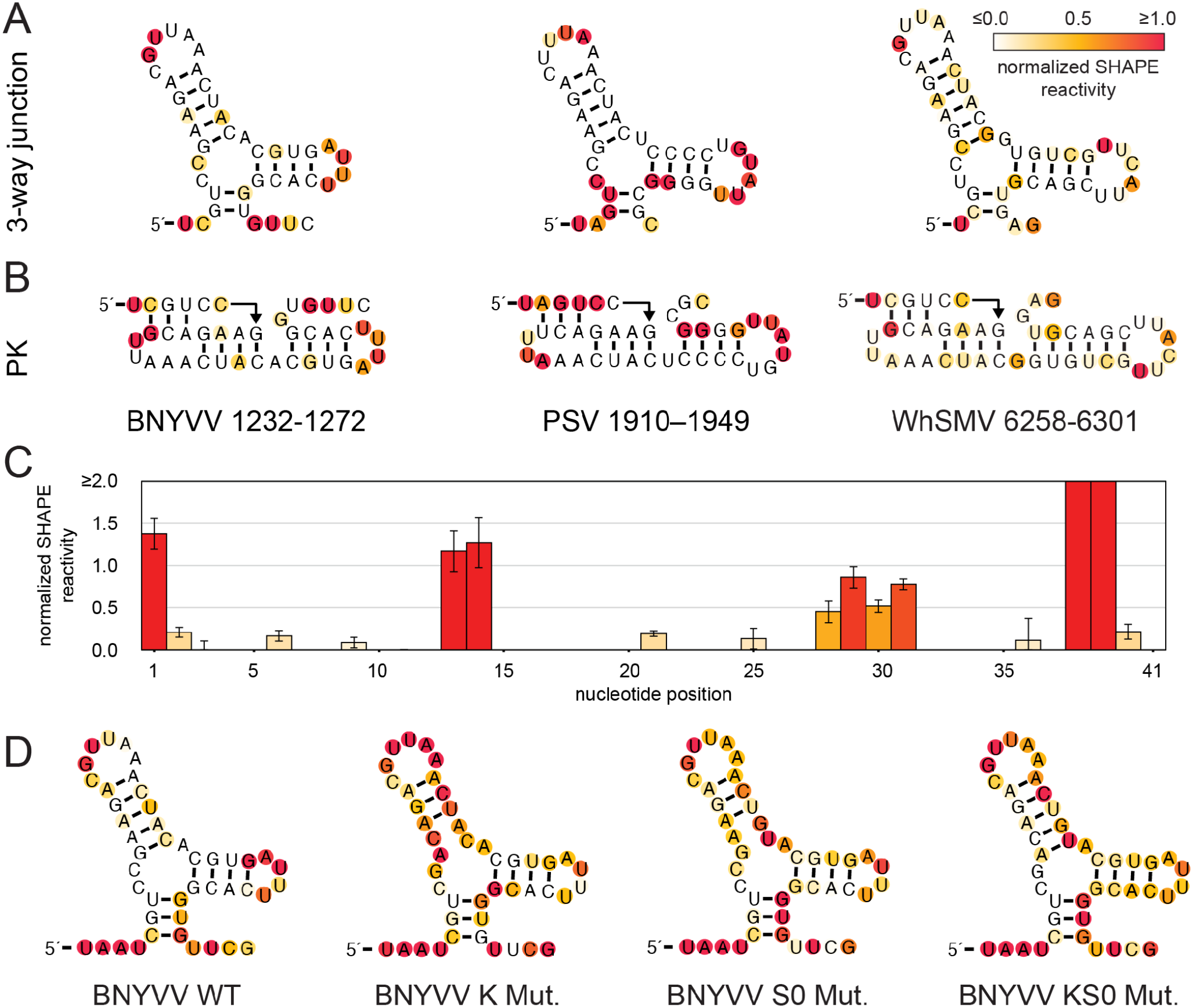
Chemical probing support of Class 4 xrRNA folds. **A and B)** NMIA-based SHAPE chemical probing reactivity profiles mapped onto the three-way junction (**A**) and PK (**B**) models of three representative Class 4 xrRNAs: BNYVV (1232–1272), PSV (1910–1949), and WhSMV (6258–6301). **C)** SHAPE reactivity profile for the BNYVV 1232–1272 region. Bars show the mean and error bars indicate the standard deviation of three replicates. **D)** NMIA-based SHAPE chemical probing reactivity profiles of wild-type BNYVV and the K, S0, and KS0 mutants used in whole-plant infection assays. Reactivity data are provided in Supplemental Table S3.

**Figure 5.**
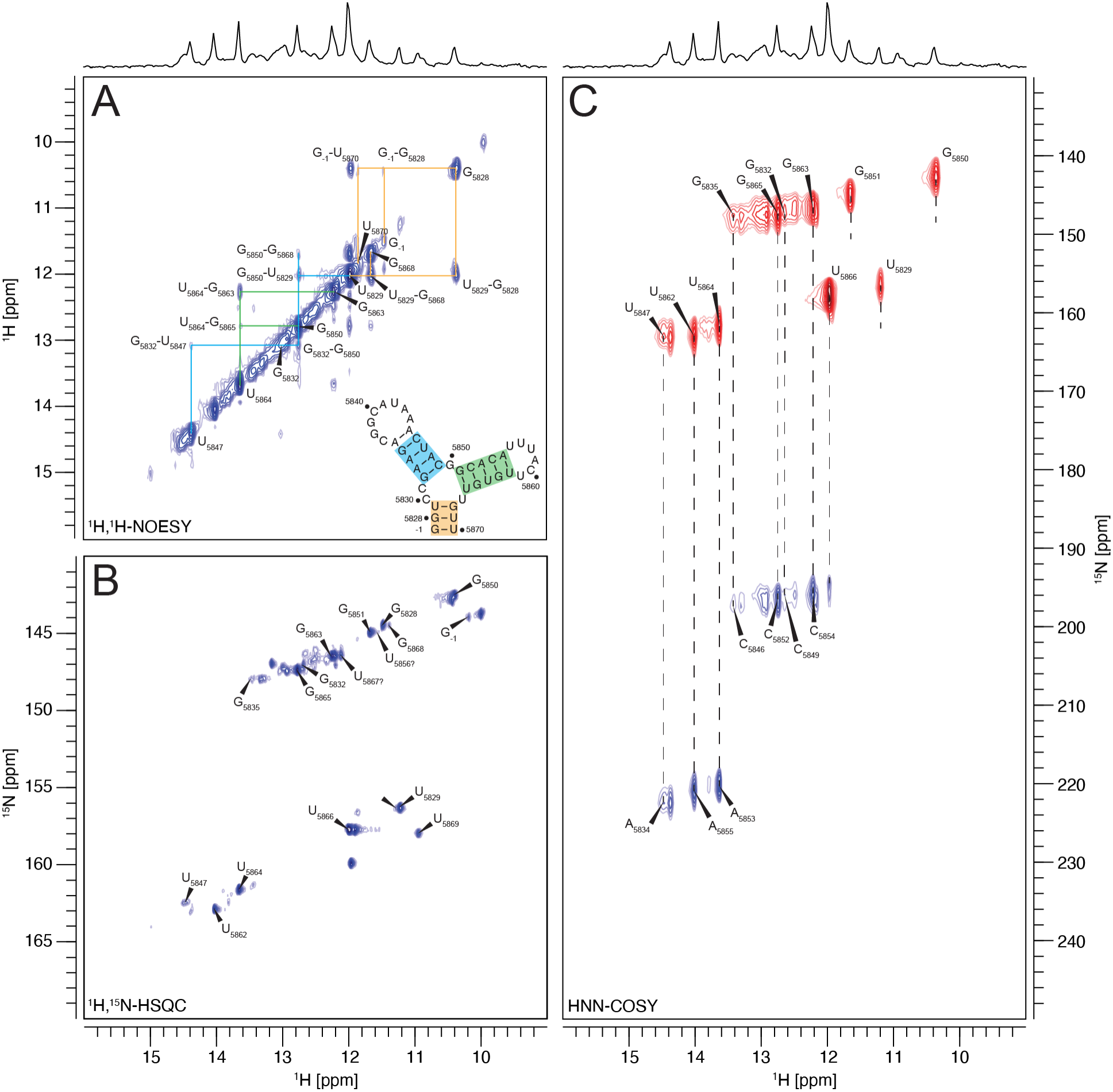
NMR assignments of the LMMV xrRNA. **A)** 2D ^1^H,^1^H homonuclear NOE spectrum measured for uniformly ^13^C/^15^N-labeled LMMV RNA. Imino cross peaks are indicated and sequential imino NOE connectivities are colored to match the stems in the inset LMMV cartoon. **B)** ^1^H,^15^N HSQC spectrum of the same RNA. Imino peaks are indicated. **C)** HNN-COSY spectrum of the same RNA. Donor imino and hydrogen-bond acceptor nitrogen correlations are indicated.

**Figure 6.**
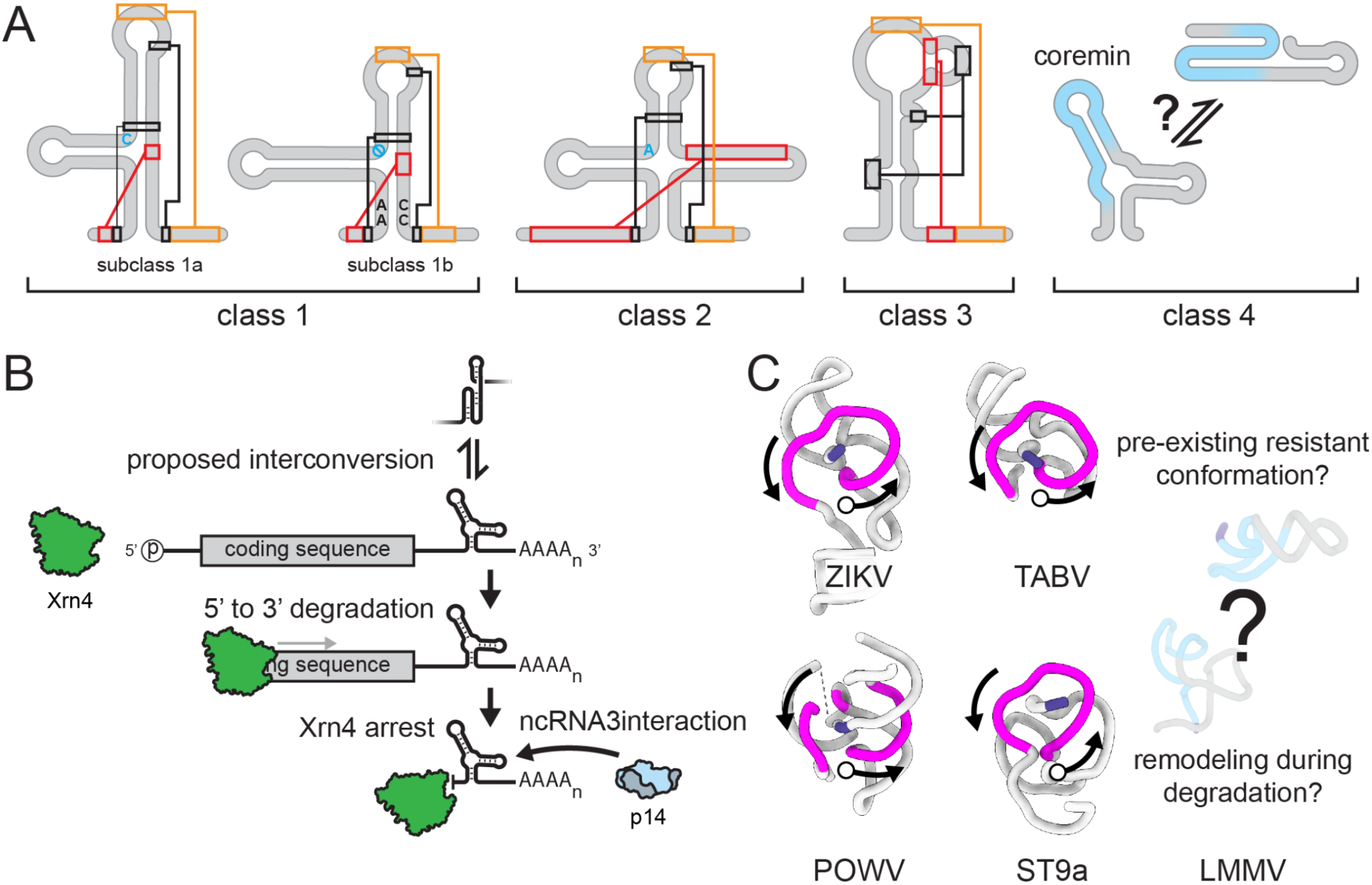
Structural comparison and proposed model of Class 4 xrRNA function. **A)** Secondary-structure models of Class 1 (subclasses 1a and 1b), Class 2, Class 3, and Class 4 xrRNAs. Tertiary interactions are indicated with lines and boxes. The coremin region is highlighted in light blue in the two proposed Class 4 models. **B)** Proposed model of Class 4 xrRNA function. Xrn4 degrades the RNA in the 5′ to 3′ direction until it is arrested by the xrRNA, producing a stable 3′ RNA fragment. Proposed interconversion between the secondary-structure models and the reported interaction of p14 with ncRNA3 in BNYVV are indicated. **C)** Representative structures of Class 1a (ZIKV; PDB: 5TPY; Akiyama et al. 2016), Class 1b (TABV; PDB: 7K16; Jones et al. 2021), Class 2 (POWV; PDB: 9DP9; Langeberg et al. 2025), and Class 3 (ST9a; PDB: 9CFN; Gezelle et al. 2025) xrRNAs. The ring-like region is highlighted in magenta and the 5′ end in blue. Putative tertiary structure models for the pseudoknot class 4 xrRNAs (details in Supplementary Figures 4, 5).

## RESULTS

### Class 4 xrRNAs are broadly distributed among positive-sense single-stranded RNA (+ssRNA) viruses

To extend previous surveys of Class 4 xrRNAs, we sought to catalog their phylogenetic distribution and identify additional candidates from which to build a consensus model. We used the bioinformatic program Infernal (Nawrocki and Eddy 2013) to search viral RNA sequences deposited in the National Center for Biotechnology Information (NCBI). We manually curated a seed alignment of the proposed two-stem fold of previously described Class 4 xrRNAs (Dilweg et al. 2019). We then used this alignment to build a consensus model for searching in the NCBI viral nucleotide sequence database. In parallel, we built a second alignment using the same sequences but with an alternative three-way junction (3WJ) fold inferred from the possible pairing interactions, prioritizing a fold that protected the previously unpaired single-stranded region. This alignment was similarly used for Infernal-based searches. Newly identified sequences were added iteratively to refine the covariance models, and the search was repeated until no additional candidates were recovered. These searches identified 70 unique candidate Class 4 xrRNA sequences. Following experimental triage, the validated alignment contained 32 entries spanning 9 viral species, 6 genera, and 6 families (Fig. 1C; Supplemental File S4). No candidates were recovered from Flaviviridae in this search, the family containing known Class 1 and 2 xrRNAs (Fig. 1C; Supplemental File S4) (Akiyama et al. 2016; Szucs et al. 2020; Jones et al. 2021; Vicens and Kieft 2021; Langeberg et al. 2025). Interestingly, the validated elements also occurred in families containing Class 3 xrRNAs (Fig. 1C) (Steckelberg et al. 2018a, 2018b, 2020).

Three secondary-structure models for this element are considered throughout. In the two-stem model of Dilweg et al. (2019), the conserved 5′ region and the downstream sequence form two hairpins, Pα and Pβ, separated by a single-stranded linker. The 3WJ model retains the downstream stem, which is the same helix in both models (P3/Pβ), and pairs the conserved 5′ region into two further stems, P1 and P2, that meet at a three-way junction. The pseudoknot (PK) model keeps the two-stem arrangement but pairs nucleotides of the coremin region with the intervening sequence, replacing the single-stranded linker with a pseudoknot (Dilweg et al. 2023a). The models agree on the downstream stem but differ in how the conserved 5′ half is paired, so discriminating among them requires evidence that reports on base pairing in that region.

We also performed exploratory searches initiated from extended 3′ UTR regions of Lamium mild mosaic virus (LMMV) RNA1 and RNA2, using iterative nhmmer/Infernal searches, rMSA, and RNAcmap3 to investigate conservation beyond the minimal motif (Supplemental Figs. S6 and S7; Supplemental File S8). These searches generated additional candidate alignments and consensus secondary-structure predictions. Their relationship to the conserved Class 4 motif remains unresolved, and these candidates were considered separately from the experimentally validated alignment and the analysis of Class 4 xrRNA distribution.

### A subset of putative Class 4 xrRNAs are resistant *in vitro*

Although the candidate Class 4 xrRNAs broadly conformed to the consensus secondary structure (Fig. 1B; Supplemental File S4), their sequence diversity motivated us to test whether representative elements could block Xrn-family exoribonucleases. We used in vitro degradation assays containing recombinant C-terminally truncated Xrn4 (Xrn4ΔC, residues 1–736) from Beta vulgaris, a natural host of the benyviruses in which Class 4 xrRNAs were first described, together with in vitro-transcribed xrRNAs containing native upstream sequence. RNAs were first treated with BdRppH, which converts the triphosphorylated transcript to the monophosphorylated substrate required by Xrn-family enzymes, then challenged by Xrn4 and resolved by denaturing polyacrylamide gel electrophoresis (PAGE). RNAs containing a functional xrRNA resisted complete degradation, yielding a 5′-truncated resistant product, whereas nonresistant RNAs did not yield a discrete resistant product (Fig. 2A).

Under these conditions, previously described Class 4 xrRNAs from beet necrotic yellow vein virus (BNYVV) and other benyviruses were resistant, recapitulating earlier findings (Flobinus et al. 2018; Dilweg et al. 2019) (Fig. 2A). Candidates identified in the bioinformatic search, however, showed a mix of resistance. Many, but not all, resisted Xrn4 (Fig. 2A). We did not identify a single sequence feature that explained the difference between resistant and nonresistant candidates, limiting the conclusions that could be drawn beyond the consensus model (Fig. 2A,B; Supplemental File S4). We used these experimental results to curate the Class 4 alignments, recalculate consensus models, and construct the covariation models (Fig. 1B). The experimentally validated alignment contained 32 xrRNAs, comprising 27 unique sequences, six of which are sequence-identical isolates and therefore contribute no independent covariation, collapsing into a single representative in the nonredundant set. This set was carried forward for R-scape analysis and construction of the final covariance model. These results validate resistance across diverse members of the class while identifying sequence and context effects that remain to be explained (Fig. 2A,B).

### Conserved sequence elements and secondary structure in Class 4 xrRNAs

We generated a consensus sequence and secondary-structure model from the 32 aligned entries representing experimentally validated, Xrn4-resistant Class 4 xrRNAs using CaCoFold (Fig. 1B; Supplemental File S4). The resulting covariation provided the strongest support for P3/Pβ, which showed covariation throughout its stem (Fig. 1B; Supplemental File S4). P3/Pβ also varied in length, ranging from 3 base pairs in the shortest candidate to 7 base pairs in the longest (Fig. 1B; Supplemental File S4). In contrast to other regions of the xrRNA, P3/Pβ showed little sequence conservation. Its variability in both length and sequence suggests that base pairing is more important than sequence identity in this region. P3/Pβ may therefore stabilize the fold or organize other elements of the xrRNA (Fig. 1B; Supplemental File S4). In contrast, the 5′ region showed a remarkable degree of sequence conservation, limiting the covariation available to test its secondary structure (Fig. 1B; Supplemental File S4). The available covariation analysis did not provide statistically significant covariation support for P2 of the 3WJ model. High conservation limits the power of covariation analysis to test this region, though this is not evidence against the proposed folds (Rivas et al. 2020b) (Fig. 1B; Supplemental File S4). Similarly, P1 did not demonstrate measurable covariation. The corresponding Pα in the two-stem model similarly lacks covariation evidence because the high sequence conservation limits the ability to distinguish among the alternative models by covariation alone.

### Mutational analysis of Class 4 xrRNAs supports a compact fold

Because covariation was limited in the most highly conserved regions, we used mutagenesis to test base pairs which could not be supported by covariation. We designed single and compensatory double mutations in all regions of the BNYVV Class 4 xrRNA (Fig. 3A–D; Supplemental Fig. S1). Mutations that disrupted P1, P2, and P3 strongly reduced or abolished resistance (Fig. 3B). Compensatory mutations on the opposing strand restored Watson-Crick-Franklin pairing and recovered resistance for P3, though neither the P1 nor the P2 compensatory mutations restored resistance. Similarly, substitutions in junction 1 (J1) and loop 2 (L2) abolished activity, supporting the importance of the coremin sequence in forming the resistant fold, while mutations to junction 2 (J2) and loop 3 (L3) did not have an effect on resistance, in agreement with the sequence variability observed in the covariation model (Fig. 3C). A set of coremin mutations, K, S0, and KS0, associated with whole-plant infection studies (Janzam 2025) was also tested (Fig. 3D). These mutations were also assayed in whole-plant infections, where disruption of the coremin region or its replacement with the motif of another viral species (i.e., LMMV) prevented accumulation of the 3′ degradation product (Fig. 3E; Supplemental Fig. S9) and viral long-distance movement. When probed by selective 2′-hydroxyl acylation analyzed by primer extension (SHAPE), each mutant was globally more reactive than wild type (Fig. 4D). In all cases, these disruptive mutations resulted in loss of Xrn4 resistance. The compensatory mutations rescuing the downstream stem but not the coremin region indicate that the conserved 5′ nucleotides are required as sequence and not only as pairing partners.

### Defining the minimal BNYVV Class 4 xrRNA

Previous work defined the general boundaries of Class 4 xrRNAs (Flobinus et al. 2018; Dilweg et al. 2019), but a more precise definition of the 5′ and 3′ boundaries could provide insight into both their structure and mechanism. We therefore used capillary electrophoresis to map the Xrn4 stop site to the base of P1 (Fig. 3F,H), consistent with the presence of the resistant motif beginning at or near this position in BNYVV. Because of the conservation of the coremin sequence, it is likely this holds across all members of this class. We also made systematic 3′ truncations of the BNYVV xrRNA a single-nucleotide at a time to define the exact 3′ extent of the minimal motif necessary for Xrn4 resistance. Resistance comparable to that of the full-length construct was retained until the RNA was shortened to the base of P1 (Fig. 3G,H). Notably, further truncation up to 3 nucleotides into the base of P1 weakened resistance, with a small population demonstrating apparent resistance, before additional encroachment into P3 abolished it totally (Fig. 3G,H). The resistance pattern of the 3′ truncations was more consistent with the 3WJ model, whereas the two-stem or PK model could not fully account for the 3′ sensitivity. We expect both boundaries to be broadly consistent across the class, but are more confident about the 5′ boundary because of the extreme sequence conservation of the coremin region, whereas the 3′ boundary is more ambiguous given the sequence diversity 3′ of the motif and the variation in P1 length among members of the 3WJ model.

### Chemical probing supports the proposed Class 4 xrRNA fold

Because limited covariation in the 5′ region prevented a rigorous test of the complete secondary structure, we used an orthogonal experimental method, *in vitro* selective 2′-hydroxyl acylation analyzed by primer extension (SHAPE) probing, to query the fold of several representatives of the class. SHAPE reports local 2′-hydroxyl reactivity: high reactivity is generally associated with flexible or unpaired nucleotides, whereas low reactivity is consistent with base pairing or other structural constraints (Merino et al. 2005; Wilkinson et al. 2006). We probed several representative Class 4 xrRNAs; shown here are BNYVV, peanut stunt virus (PSV), and wheat stripe mosaic virus (WhSMV). We treated these RNAs with N-methylisatoic anhydride (NMIA) and mapped the reactivities onto both the 3WJ and PK secondary-structure models (Fig. 4A,B). In each RNA, the reactivity profiles were more consistent with the 3WJ model, though some reactivity cannot be fully explained by either model, suggesting additional folding constraints and backbone flexibility that we cannot currently explain. Specifically, regions expected to be unpaired, including sequences in L2 and L3, were reactive, whereas the proposed P2 and P3 stems were generally protected (Fig. 4A,B). The linker between Pα and Pβ, which the two-stem model predicted to be single stranded, was strongly protected (Fig. 4A,B). This protection is consistent with the 3WJ model or the possibility that the linker participates in higher-order structure or another stabilizing interaction not captured by the covariation analysis, such as the PK model. Overall, the SHAPE data are consistent with the 3WJ secondary structure and identify a protected region shared among the tested RNAs, but do not uniquely distinguish base pairing from other structural constraints (Fig. 4A,B).

The ambiguity in the bioinformatic and experimental lines of evidence motivated high-resolution structural experiments to determine the exact topology of this class of xrRNA. To this end, we pursued both x-ray crystallography of several members of this class and derivatives thereof as well as a recently described scaffold-based approach for small-RNA cryoEM (Langeberg and Kieft 2023). While crystallography yielded high-quality crystals for multiple constructs diffracting to 3 Å resolution (Supplemental Fig. S3) and cryoEM produced multiple reconstructions, we were unable to phase the crystals (with an estimated 21–24 molecules in the asymmetric unit) and the appended xrRNA of the cryoEM constructs was too dynamic to resolve in all cases. We therefore turned to a structural approach more suited to small, dynamic RNAs, NMR.

### NMR spectroscopy and resonance assignment support a revised three-stem model

The NMR experiments examined base pairing in a uniformly ^13^C/^15^N-labeled LMMV xrRNA. The experiments focused on stabilized imino protons from G and U nucleotides, which report on base pairing (Fürtig et al. 2003) and can be assigned through complementary heteronuclear single-quantum coherence (HSQC), HNN correlation spectroscopy (HNN-COSY), H(N)CO correlation, and nuclear Overhauser effect spectroscopy (NOESY) spectra.

We first recorded a two-dimensional (2D) ^1^H,^1^H-NOESY spectrum centered in the imino region and a ^1^H,^15^N imino HSQC spectrum. Imino signals from base-paired G and U nucleotides are stabilized, whereas exposed imino protons are broadened by exchange and may not be observed (Fürtig et al. 2003). The 3WJ model of LMMV (Fig. 5A) predicted 7 base-paired U nucleotides and 8 base-paired G nucleotides. In the ^1^H,^15^N imino HSQC we observed 7 strong U peaks and one peak of intermediate intensity, which we assigned to U5867, together with 9 strong G peaks (Fig. 5A,B). Combined with the sequential assignments from the ^1^H,^1^H-NOESY spectrum, these data support a dominant conformation consistent with the 3WJ model and suggest that G5850–U5867 also forms a base pair in this RNA. We next used an HNN-COSY experiment to identify the nitrogen hydrogen-bonded to each imino proton through the hydrogen-bond-mediated ²hJNN coupling (Dingley and Grzesiek 1998). The spectrum supported 3 U-A and 4 G-C base pairs, with additional weaker signals that may represent further G-C pairs (Fig. 5C). A complementary H(N)CO spectrum (Fiala et al. 2004) independently identified 3 U-A pairs and provided sufficient signal to assign 3 G-U pairs and the single proposed U-U pair. These spectra therefore account for the dominant imino signals expected from the 3WJ fold with weaker peaks consistent with minor or partially populated states (Fig. 5A–C, Supplemental Fig. S8).

To place the base pairs within the LMMV sequence, we recorded a 2D ^1^H,^1^H-NOESY spectrum (Fig. 5A), which reports on protons within approximately 6 Å (Vögeli 2014). Sequential NOE connectivities allowed us to assign neighboring imino resonances and link the base pairs to specific nucleotide positions. The resulting NOESY walks defined three helices that map to P1, P2, and P3 in the 3WJ model (Fig. 5A). The NOESY data were therefore consistent with the base pairs identified by HSQC, HNN-COSY, and H(N)CO and established their connectivity within the RNA (Fig. 5A–C). Taken together, the base-pairing experiments identified 4 G-C pairs, 3 U-A pairs, and 5 additional pairs between U and G nucleotides. NOESY assignment indicated that the latter form 5 G-U pairs. The spectra also supported a partially formed U-U pair. These interactions are mapped onto the revised base-pairing model in Supplemental Fig. S2 (Fig. 5A–C).

### NMR-derived structural model

In addition to NOE cross peaks that established the base-pairing network, we identified contacts involving the junction between the three stems. Because normalization to diagonal peak intensities was not reliable, these cross peaks could not be converted into quantitative distances for high-confidence structure determination. We therefore treated each as an upper distance limit of approximately 5.5 Å (Supplemental Table S1) and combined these restraints with the base-pairing restraints in CYANA (Güntert 2003, 2009). Excluding L2 and L3, the five conformers with the lowest target functions had backbone and heavy-atom root-mean-square deviations (RMSDs) of 6.2 and 6.5 Å, respectively (Supplemental Fig. S4). While the ensemble is not sufficiently defined to support a high-resolution structure, the three helices are maintained in all five conformers, though their relative orientation cannot be determined and the global topology of the Class 4 fold is therefore not established (Supplemental Fig. S4). To further query their global topology, we predicted two 3D conformations for the 44-nt construct using RNAComposer and the NMR-derived 2D structure, corresponding to two 3WJ conformations (Supplemental Figs. S4B,C and S5). These predicted models demonstrate probable alternate orientations of the helices, resulting from the respective 3WJ topologies. For the 44-nt construct, we additionally applied AlphaFold 3 (AF3) (Abramson et al. 2024), which predicted a pseudoknot (PK) conformation comprising the A5834–U5847 and G5835–C5846 pairs between the coremin loop and spacer (Supplemental Fig. S4D). For a single-nucleotide 5′ extension, termed the 45-nt construct, the AF3 model contained one PK interaction (A5834–U5847) (Supplemental Fig. S4E). Based on these observations and the PK architecture proposed by Dilweg and coworkers (Dilweg et al. 2019, 2023a), and our work here, we modeled a PK conformation for the 45-nt construct using RNAComposer (Popenda et al. 2012) (Supplemental Fig. S4F). This model contains the G5832–C5849 and A5834–U5847 pairs along with a weak G5835–C5846 interaction (Supplemental File S9). These PK models are largely consistent with the expected topology based on our previous bioinformatic and experimental data.

### NMR evidence for conformational heterogeneity

While performing analysis, we noted weak and split peaks throughout the NMR spectra, indicating conformational heterogeneity (Palmer 2014). The junction nucleotide U5847 showed split signals in the HSQC, HNN-COSY, and NOESY spectra. In the NOESY spectrum, one U5847-associated tower contained cross peaks supporting P2, whereas the other did not. Additional splitting occurred for NOESY cross peaks involving nucleotide pairs 5828/5869, 5832/5847, and 5835/5847 and for nucleotides 5851 and 5870, while signals from nucleotides 5862 and 5863 were broadened. HNN-COSY splitting was most prominent for nucleotides 5835 and 5847 but was also evident at positions 5850, 5851, 5862–5864, 5866, and 5869; signals from nucleotides 5868 and 5870 were not detected. The strongest splitting and broadening clustered in P2, consistent with one or more minor conformations in slow exchange with the dominant state (Palmer 2014) (Fig. 5A–C, Supplemental Fig. S8), though the current data do not permit further structural characterization of these states. This is consistent with the heterogeneity observed in the single-particle cryoEM performed on these constructs and may indicate biologically relevant conformational dynamics.

## DISCUSSION

Across known examples, exoribonuclease-resistant RNAs use a specific, conserved fold to block 5′ to 3′ exoribonuclease enzymes like Xrn1 and Xrn4, which are capable of degrading most structured RNAs (Chang et al. 2011; Jinek et al. 2011). Studies of several xrRNA classes have characterized this common topological feature, a ring-like structure that encircles the RNA’s 5′ end and prevents the approaching exoribonuclease from resolving the fold and degrading the RNA to completion. However, different sequences, secondary structures, and tertiary interactions can create this topology, revealing considerable diversity in how resistance is achieved (Steckelberg et al. 2018a, 2020; Jones et al. 2021; Langeberg et al. 2025). By comparison to other classes, the structural basis of resistance in Class 4 xrRNAs remains less well understood. Their small size and strong conservation of the coremin region have complicated efforts to resolve a conserved structure from sequence-specific constraints. Our results extend the experimental characterization of this class and clarify its functional and base-pairing requirements, providing insight into how this compact RNA organizes a fold capable of stalling Xrn4.

Our bioinformatic searches expanded the set of candidate Class 4 xrRNAs relative to the experimentally unverified alignment reported previously (Vicens and Kieft 2021), and we additionally tested those candidates comprehensively, which allowed us to examine conserved features across the alignment restricted to elements of demonstrated activity. Importantly, we note that the current approaches for bioinformatically identifying members of this class have a high apparent false-positive rate requiring manual experimental triage for inclusion in this class. This differs from the uniformly resistant behavior reported previously (Dilweg et al. 2023b), which may reflect the enzyme use and the search strategy. In our assays we used the native plant enzyme Xrn4 rather than yeast Xrn1, and used covariance-model searches with Infernal rather than sequence-similarity searches, which recover more divergent candidates and therefore a larger proportion of inactive ones. Alternatively, this may reflect additional sequence requirements not captured in the experimental constructs and alignments of the minimal elements, though experiments with extended local genomic contexts argue against this. The downstream P3/Pβ stem shows the strongest covariation support, with changes in sequence and length accommodated while pairing is maintained. In contrast, the highly conserved 5′ region contains too little variation to distinguish alternative pairing arrangements by covariation. We therefore considered both the previously proposed two-stem structure and an alternative 3WJ structure that incorporates the conserved spacer into a helix. These models identify different ways of organizing the same conserved sequence, but their relative support depends on experimental information beyond sequence conservation. Most promising may be a hybrid model which takes features from both proposed consensus folds that are not mutually exclusive, adopting a singly pseudoknotted arrangement reminiscent of the doubly-pseudoknotted fold of flaviviral xrRNAs of class 1a, 1b, and 2.

The proposed PK model brings together features of these two arrangements. It retains the 5′ hairpin Pα while introducing interactions between its loop and the conserved spacer, including contacts assigned to P2 in the 3WJ model. Thus, formation of these contacts can be accommodated without replacing Pα with the terminal P1 stem. This model also connects our observations to previous work proposing a noncanonical pseudoknot between the coremin loop and spacer (Dilweg et al. 2019, 2023a). Because a pseudoknot in LMMV would require a stem interrupted by a noncanonical A·A pair, and because related pseudoknots have been linked to programmed ribosomal frameshifting and may therefore not be conserved in every homolog (Dilweg et al. 2023a), the 3WJ-like pairing we observe in LMMV could reflect a subdivision of Class 4 xrRNAs into members with and without a pseudoknot. Alternatively the pseudoknot type may represent a further subclassification within class 4 xrRNAs, potentially resolving why some homologs conform to this secondary structure better than others. An important distinction is that evidence for interactions within this conserved region may support features shared between the PK and 3WJ models, while leaving the arrangement of the 5′ strand unresolved. The PK model therefore offers a structural explanation that can be evaluated alongside the two-stem and 3WJ models. Consistent with this, AF3 predicted pairing between the coremin loop and spacer (A5834–U5847, and G5835–C5846 in the 44-nt construct) without NMR restraints (Supplemental Fig. S4D,E). While these predictions do not establish that the pseudoknot forms in solution, they support its structural plausibility. Notably, our register differs from the published proposal, and it accounts for the failure of a previously reported compensatory pair that was designed around a base pair our model does not contain (Dilweg et al. 2023a). Published compensatory substitutions that did restore resistance (Dilweg et al. 2019) correspond to pairs present in the PK model but absent from the 3WJ model, which supports a functional role for these pairs.

The mutational results reveal different requirements within the two halves of the RNA. Disruption and compensatory restoration of P3/Pβ pairing, together with its covariation, establish the importance of this stem for resistance. Substitutions in the conserved coremin region are less readily interpreted through secondary structure alone. In particular, substitutions designed to restore P2 pairing did not restore resistance, suggesting that nucleotide identity contributes to function beyond the ability to form the proposed helix; an equivalent compensatory pair was previously reported not to restore the structure in this region previously (Dilweg et al. 2023a). These nucleotides could participate in noncanonical pairs, base triples, or stacking interactions that organize the resistant fold. Similar sequence-specific requirements occur in other xrRNAs. For example, the polerovirus and Tamana bat virus (TABV) xrRNA structures contain interaction networks whose importance is not apparent from their secondary structures alone (Steckelberg et al. 2020; Jones et al. 2021). As with P2, P1 compensatory mutations did not recover resistance, so the mutational data do not independently support the terminal P1 stem. The overlapping pairing possibilities in this region leave Pα as a plausible alternative organization of the 5′ strand.

Together, these observations suggest that the conserved coremin region forms an interaction network in which local pairing and tertiary organization are closely coupled. A substitution intended to test one pair may therefore disrupt additional contacts or alter the folding pathway. This could explain why P3/Pβ tolerates substantial sequence variation while apparently compensatory changes in the coremin region fail to recover resistance. It also suggests that the strong conservation of the coremin sequence reflects requirements that extend beyond maintaining the helices depicted in the competing models. Identifying these additional interactions will be necessary to explain both the conserved sequence and its sensitivity to substitution.

The boundaries of the resistant element provide further constraints on its organization. In the tested BNYVV construct, residues downstream of P3/Pβ contribute to resistance; in the 3WJ model these residues form the 3′ strand of P1, and only the terminal three nucleotides are unassigned in both models. These residues could stabilize tertiary contacts, influence folding, or affect how the RNA encounters Xrn4. Their contribution indicates that the functional element extends beyond the downstream stem, although the precise requirements may differ among homologs and sequence contexts. At the 5′ boundary, the mapped stop site identifies where degradation terminates. Interpreting that position in relation to the competing models will help define which interactions can remain intact when the RNA engages the enzyme.

The NMR analysis provides an orthogonal view of pairing within the conserved region. Assignments in the LMMV RNA support base-pairing connectivities consistent with the proposed three-stem arrangement, while additional contacts constrain the organization of the junction, providing structural information that could not be obtained from covariation or mutagenesis alone. The integration of these data across the class requires additional consideration of both the contacts shared between models and the differences between the RNAs examined. In this case, the mutational analysis used BNYVV, whereas the NMR experiments examined LMMV. While related RNAs may preserve interactions required for resistance, they may differ in their conformations or folding pathways. The split and broadened NMR signals further indicate that the isolated LMMV RNA populates multiple structural states, raising the possibility that alternative arrangements contribute to its folding or function.

Conformational rearrangement has a precedent in other xrRNA classes, dianthovirus xrRNAs can use degradation-linked unwinding to promote formation of the resistant pseudoknot, while the Class 2 flavivirus xrRNA may undergo remodeling of the extended ring as the enzyme approaches (Steckelberg et al. 2018a; Langeberg et al. 2025). These studies show that interactions important for folding need not all remain intact during the stalling event. For Class 4 xrRNAs, alternative arrangements of the conserved region could likewise represent states sampled before or during degradation. Some contacts might be retained while others reorganize to establish the resistant structure. This possibility connects the competing models to the observed conformational heterogeneity, although the NMR states have not yet been assigned to steps in the resistance mechanism. Moreover, formation of a pseudoknot would be only part of the explanation; the arrangement of that interaction relative to the 5′ strand must also account for how the RNA blocks the enzyme.

The biological functions of coremin-containing RNAs may impose additional requirements on this fold. In BNYVV, production of noncoding RNA3 (ncRNA3) contributes to silencing suppression and long-distance movement (Peltier et al. 2012; Flobinus et al. 2016), and ncRNA3 interacts with p14 in a pathway affecting its association with the host factor DRB4 (Chiba et al. 2013; Flobinus et al. 2018; Janzam et al. 2026). Conservation could therefore reflect requirements for both generating ncRNA3 and supporting its subsequent interactions during infection. The sequence dependence observed in our assays nevertheless establishes that substantial constraints arise from the RNA’s intrinsic ability to resist Xrn4. Protein binding could modulate folding or accumulation in infected cells, but resistance by the active constructs does not require viral proteins. Conservation may also be constrained by interactions outside the element itself. The benyvirus coremin xrRNAs direct the formation of viral chimeric RNAs through an intermolecular base-pairing interaction between the coremin region and the coat-protein gene of RNA2 (Nemes et al. 2023), providing a further requirement that the extreme conservation of this sequence may reflect. The variable behavior of candidate RNAs also emphasizes the importance of experimental validation, because sequence similarity and a plausible secondary structure do not necessarily confer resistance under the conditions tested.

The distribution of Class 4 motifs across diverse viral lineages provides additional opportunities to understand which interactions are conserved and which can vary. Their occurrence in families containing other xrRNA classes further expands the known structural strategies associated with resistance, although their evolutionary relationships remain to be established. Our findings substantially clarify the functional and base-pairing requirements of Class 4 xrRNAs, while the topology and structural changes responsible for stalling remain unresolved. The shared and competing interactions identified here define the central mechanistic problem; how the conserved coremin region, downstream stem, and flanking residues cooperate to organize a structure that arrests a processive exoribonuclease.

## METHODS

### Class 4 xrRNA bioinformatic searches and consensus-model generation

An alignment of previously described Class 4 xrRNAs was generated from published sequences (Dilweg et al. 2019). Infernal version 1.1.5 (Nawrocki and Eddy 2013) was used to query a database containing all +ssRNA virus sequences deposited in NCBI and retrieved in October 2026. Sequences identified by Infernal were added to the starting alignment to generate updated covariance models for iterative searches. Only candidates below an Infernal E-value threshold of 0.01 were retained. After duplicate removal, the search yielded 70 unique candidate Class 4 xrRNAs. The final alignment and model contained 32 entries, assembled from previously described Class 4 elements together with search candidates retained after experimental triage rather than as a simple subset of the search output. These 32 accessions comprise 27 unique sequences, six BNYVV isolates being sequence-identical, and span 9 viral species, 6 genera and, 6 families. CaCoFold in R-scape version 2.6.6 (Rivas et al. 2017; Rivas 2020a) was used to generate the consensus sequence, secondary-structure model, and covariation analysis, and the model was rendered with R2R (Weinberg and Breaker 2011). Seed alignments, all viral hits, and dereplicated hit alignments are provided in Supplemental Files S1–S3, respectively. The experimentally validated alignment is provided in Supplemental File S4, and short- and long-register PK annotations are provided in Supplemental File S5. Four alternative secondary-structure annotations on a common alignment are compared in Supplemental File S6. The 3WJ and two-stem covariance models are provided in Supplemental File S7.

Exploratory searches were conducted separately using extended 3′ UTR regions of LMMV RNA1 (NC_023016.1, nucleotides 5818–6080) and RNA2 (PZ293818.1, nucleotides 3477–3877). Queries were searched against an NCBI Virus dataset comprising Riboviria sequences associated with Viridiplantae hosts, downloaded on October 13, 2026. Three successive nhmmer searches (HMMER version 3.4; Wheeler and Eddy 2013) used E-value thresholds of 10, 1, and 0.1, respectively, followed by an Infernal search (version 1.1.5) with an E-value threshold of 10 following a similar approach as reported in (Gao et al. 2021; Magnus et al. 2025). In parallel, alignments for both query regions were generated using rMSA (Zhang et al. 2023) and RNAcmap3 (Chen et al. 2024), using the same target database. The rMSA workflow also used Rfam version 15.1 and RNAcentral version 28.0. Consensus secondary structures and covariation were analyzed separately for each alignment using CaCoFold in R-scape version 2.6.6. Consensus diagrams were rendered from the corresponding R2R alignment files using the integrated R2R pipeline. Alignment depth and average pairwise identity were calculated using esl-alistat from the Easel/HMMER suite, using the final Infernal alignments for the iterative nhmmer and Infernal search pipeline and the alignments generated by rMSA and RNAcmap3. Effective sequence numbers (Neff) were calculated using NEFFy (Haghani et al. 2026), with the default sequence similarity threshold of 0.8, no length normalization (--norm=2), and gap cutoffs of 0.5 and 1 in separate calculations (--gap_cutoff=0.5 and --gap_cutoff=1). The RNA alphabet was used for iterative-search and RNAcmap3 alignments, and the DNA alphabet was used for the T-encoded rMSA alignments. The Neff values shown in Supplemental Figs. S6 and S7 were calculated with a gap cutoff of 1. Consensus diagrams and alignment statistics are shown in Supplemental Figs. S6 and S7, and all six input alignments are provided in Supplemental File S8.

### Expression of *Beta vulgaris* Xrn4ΔC

DNA encoding C-terminally truncated B. vulgaris Xrn4 (Xrn4ΔC) residues 1–736 (GenBank XP_010674889.1) was purchased as an Escherichia coli (E. coli) codon-optimized double-stranded DNA (dsDNA) gBlock (Integrated DNA Technologies [IDT]) and cloned into pET24a(+) with an in-frame C-terminal hexahistidine tag. Protein was expressed in BL21(DE3) cells grown in Luria–Bertani (LB) medium to an optical density at 600 nm (OD_600_) of 0.6 and induced with 500 µM isopropyl β-D-1-thiogalactopyranoside (IPTG) overnight at 18 °C. Cells were resuspended in 20 mM Tris-HCl (pH 7.0), 500 mM NaCl, 2 mM β-mercaptoethanol, 10% (v/v) glycerol, and cOmplete ethylenediaminetetraacetic acid (EDTA)-free protease inhibitors (Roche), then sonicated on ice for 2 min using 20-s pulses separated by 40-s rests at 75 W. Lysate was clarified at 30,000 × g for 30 min at 4 °C. The soluble fraction was purified by nickel-affinity chromatography in 20 mM Tris-HCl (pH 7.0), 150 mM NaCl, 200 mM imidazole, 10% glycerol, and 2 mM β-mercaptoethanol. Xrn4ΔC was exchanged into 50 mM Tris-HCl (pH 8.0), 150 mM NaCl, 2 mM dithiothreitol (DTT), and 50% glycerol, concentrated to 1.0 mg mL^−1^, and stored at −80 °C with working stocks at −20 °C.

### Expression of *Bdellovibrio bacteriovorus* RNA pyrophosphohydrolase (BdRppH)

A plasmid encoding BdRppH (UniProt Q6MPX4_BDEBA/Q6MPX4) (Messing et al. 2009) with an in-frame hexahistidine tag was provided by J. Belasco (New York University). BdRppH was purified as described above for Xrn4ΔC, concentrated to 12 mg mL^−1^ in 25 mM Tris (pH 7.5), 150 mM NaCl, 1 mM DTT, and 50% (v/v) glycerol, and stored at −80 °C.

### *In vitro* RNA transcription

DNA templates were prepared from gBlock fragments cloned into pUC19 or from overlapping oligonucleotides. Templates were amplified in 200-µL polymerase chain reactions (PCRs) containing 100 ng plasmid DNA, 0.5 µM forward and reverse primers with an upstream T7 promoter (Supplemental Table S2), 500 µM dNTPs, 25 mM TAPS-HCl (pH 9.3), 50 mM KCl, 2 mM MgCl_2_, 1 mM β-mercaptoethanol, and Phusion DNA polymerase (New England BioLabs). Amplification was confirmed by 1.5% agarose gel electrophoresis. Transcription reactions contained approximately 0.1 µM template DNA, 10 mM NTPs, 75 mM MgCl_2_, 30 mM Tris-HCl (pH 8.0), 10 mM DTT, 0.1% spermidine, 0.1% Triton X-100, and T7 RNA polymerase and were incubated overnight at 37 °C. Insoluble pyrophosphate was removed by centrifugation at 5,000 × g for 5 min. RNA was precipitated with 3 volumes of ethanol at −80 °C for at least 1 h, collected at 21,000 × g for 30 min at 4 °C, resuspended in 9 M urea loading buffer, and purified by 10% denaturing PAGE. Bands were visualized by ultraviolet (UV) shadowing, excised, and crush-soaked overnight at 4 °C in diethyl pyrocarbonate (DEPC)-treated water. RNA was concentrated with Amicon spin concentrators and stored at −80 °C with working stocks at −20 °C.

For NMR constructs, 10-mL transcription reactions were prepared as scaled versions of those described above using uniformly ^13^C/^15^N-labeled NTPs (Silantes). To avoid contamination with water-soluble acrylamide oligomers, RNA was purified by size-exclusion chromatography rather than denaturing PAGE (Lukavsky and Puglisi 2004), using 20 mM KH_2_PO_4_, 25 mM NaCl, and 10 mM MgCl_2_ (pH 6.4). RNA-containing fractions were concentrated to 2 mM with Amicon spin concentrators.

### RNA refolding

One-tenth volume of 10× EC3 buffer (1 M NaCl, 500 mM Tris, 100 mM MgCl_2_, 20 mM DTT, pH 7.9) was added to RNA at the concentration specified for each assay. RNA was heated to 90 °C for 3 min, cooled to room temperature for 10 min, and used immediately.

### *In vitro* RNA degradation assays

Two micrograms of RNA in a 20-µL volume was refolded as described above and divided into two 10-µL aliquots. BdRppH (1 µL) was added to both reactions. *B. vulgaris* Xrn4ΔC (BvXrn4ΔC; 1 µL) was added to one reaction, and 1 µL of Xrn4ΔC storage buffer was added to the matched control. Reactions were incubated for 2 h at 37 °C, quenched with 1 volume of 9 M urea loading buffer, resolved by 10% denaturing PAGE, and visualized by methylene blue staining.

### Mapping the *in vitro* Xrn4 stop site

RNA was treated with BdRppH and Xrn4ΔC as described above, alongside a nondegraded control, then recovered by ethanol precipitation and resuspended in DEPC-treated water. RNA was heated to 90 °C for 5 min and cooled to ambient temperature in 50 mM HEPES-KOH (pH 8.0), 10 mM MgCl_2_, and 3 nM 5′-6-carboxyfluorescein (FAM)-labeled reverse-transcription primer (Supplemental Table S2). Reverse transcription was performed with SuperScript III (Invitrogen) at 48 °C for 1 h. RNA was hydrolyzed with 200 mM NaOH at 90 °C for 5 min, and the reaction was neutralized with acid-quench solution containing 250 mM sodium acetate (pH 5.2), 250 mM HCl, and 500 mM NaCl. DNA was recovered with magnetic beads, washed twice with 70% ethanol, and eluted in GeneScan 350 ROX size standard (Thermo Fisher Scientific) in Hi-Di formamide. Products were resolved on an Applied Biosystems 3500 XL capillary electrophoresis instrument and analyzed with the HiTRACE RiboKit (Yoon et al. 2011; Kim et al. 2013; Kladwang et al. 2014; Lee et al. 2015).

### SHAPE chemical probing

NMIA-based SHAPE probing was performed as described previously (Cordero et al. 2014). RNA was heated at 90 °C for 5 min, cooled to room temperature, supplemented with MgCl_2_, and incubated for 20 min. Refolded RNA was modified for 15 min at room temperature in reactions containing 120 nM RNA, 6 mg/mL NMIA or an equivalent volume of DMSO, 50 mM HEPES-KOH (pH 8.0), 10 mM MgCl_2_, and 3 nM 5′-FAM-labeled reverse-transcription primer. Reactions were quenched by adding NaCl and Na-MES (pH 6.0) to final concentrations of 500 and 50 mM, respectively. Modified RNA was recovered using oligo(dT) magnetic beads (Invitrogen Poly(A)Purist MAG Kit), washed twice with 70% ethanol, and resuspended in water. Primer extension was performed with SuperScript III reverse transcriptase (Invitrogen) at 48 °C for 1 h. RNA templates were then hydrolyzed with 200 mM NaOH at 90 °C for 5 min, and hydrolysis was stopped with 250 mM sodium acetate (pH 5.2), 250 mM HCl, and 500 mM NaCl. Fluorescent cDNA products were recovered using magnetic beads, washed twice with 70% ethanol, and eluted in Hi-Di formamide containing GeneScan 350 ROX Size Standard. Products were resolved using an Applied Biosystems 3500 XL Genetic Analyzer, and SHAPE reactivities were calculated with HiTRACE, background-subtracted, normalized to flanking reference hairpins, and mapped onto the proposed secondary structures.

### BNYVV RNA3 transcription and plant infection

Plasmids were linearized downstream of the 3′ poly(A) tract with HindIII, and capped run-off RNA3 transcripts were produced using T7 RNA polymerase (Ziegler-Graff et al. 1988). For infection experiments, 0.5 µg of freshly prepared RNA3 transcript was mixed with RNA from the transcript-derived BNYVV isolate Stras12, containing RNA1 and RNA2 (Quillet et al. 1989). Stras12 RNA supplemented with RNA3 transcripts was inoculated onto each of the first true leaves of approximately 15-day-old *Beta macrocarpa* plants. The Stras12 RNA concentration in the inoculum was adjusted in preliminary assays to produce 50– 100 local lesions per leaf of *Chenopodium quinoa* (Jupin et al. 1990).

### Analysis of viral RNA

RNA was extracted from upper leaves at 21–30 days post-infection using the Pol extraction procedure (Jupin et al. 1990). Total RNA was separated by formaldehyde–agarose gel electrophoresis and transferred by capillary blotting to Hybond-N+ membranes using 20× SSC. After UV fixation, total RNA was visualized by ethidium bromide staining, and viral RNA was detected by northern hybridization using ³²P-labeled RNA3-specific probes (Lemaire et al. 1988). The accumulation of ncRNA3 was confirmed by 5′ RACE experiments, as described (Peltier et al. 2012).

### NMR spectroscopy

Uniformly ^13^C/^15^N-labeled LMMV xrRNA (2 mM) was prepared in 20 mM potassium phosphate, 25 mM NaCl, and 10 mM MgCl_2_ (pH 6.4) with 5% D_2_O in a 5-mm Shigemi tube. Experiments were recorded at 5 °C. Amino and imino ^15^N–^1^H HSQC spectra were acquired on a Varian 900-MHz spectrometer equipped with a 5-mm triple-resonance ^1^H/^13^C/^15^N cold probe and Z-axis gradient. HNN-COSY (Dingley and Grzesiek 1998), ^1^H,^1^H-NOESY, and H(N)CO (Fiala et al. 2004) experiments were acquired on a Bruker 600-MHz spectrometer equipped with a 5/3-mm triple-resonance ^1^H/^13^C/^15^N/^19^F cryoprobe, using TopSpin v7. ^15^N–^1^H HSQC: Spectra were recorded with 94 and 3,526 complex points in the ^15^N and ^1^H dimensions, respectively, 128 scans, a 1.7-s interscan delay, and spectral widths of 40 and 24.8 ppm. The amino and imino 15N carrier frequencies were centered at 85 and 155 ppm, respectively. Water suppression used a standard WATERGATE sequence (Piotto et al. 1992). HNN-COSY: Spectra were recorded with 128 and 2,048 complex points in the indirect 15N and direct 1H dimensions, respectively, a 1.5-s relaxation delay, 512 scans, and spectral widths of 200 and 24 ppm. The ^15^N carrier frequency was centered at 160 ppm, and water suppression used a standard WATERGATE sequence. ^1^H,^1^H-NOESY: Spectra were recorded with 256 indirect and 2,048 direct complex points, 64 scans, a 1.5-s relaxation delay, spectral widths of 24.4 ppm in both dimensions, and a 200-ms mixing time. Water suppression used a standard WATERGATE sequence. H(N)CO: Spectra were recorded with 128 and 2,048 complex points in the indirect ^13^C and direct ^1^H dimensions, respectively, 256 scans, a 1-s relaxation delay, and spectral widths of 25 and 24 ppm. The ^13^C carrier frequency was centered at 160 ppm, and water suppression used a standard WATERGATE sequence. NMR data processing and structure calculation: Spectra were processed with NMRPipe/ NMRDraw (Delaglio et al. 1995), and resonances were assigned with CCPNmr Analysis version 2.5 (Vranken et al. 2005). NOESY cross peaks involving at least one junction nucleotide (5829–5831, 5850, or 5867) or connecting two stems were converted into 26 upper-distance-limit restraints of 5.5 Å (Vögeli 2014). The assigned NOE contacts are listed in Supplemental Table S1. CYANA (Güntert 2003, 2009) base-pair restraints were applied for G-C and A-U pairs, and hydrogen-bond restraints were applied for G-U pairs. One hundred conformers were calculated using 10,000 torsion-angle annealing steps, and the five conformers with the lowest target functions were selected. No distance violation exceeded 1 Å; 5 violations exceeded 0.5 Å and 36 exceeded 0.2 Å. Twelve angle restraints were violated, and the average target function was 14 ± 0.5 Å².

### 3D structural modeling of LMMV xrRNA

The 3D models were built based on the NMR-derived 2D structure for the 44-nt construct: 5′-GGUCCGAAGACGGCAUAAACUACGGCACAUUUACUUGUGUUGUU-3′. For this, we used the fragment-based modeling tool RNAComposer (Popenda et al. 2012). Model-1 and Model-2 with different 3WJ conformations were modeled using the ‘Insert own 3D structure elements’ feature with 3WJ fragments derived from the RNAloops database (Wiedemann et al. 2022).

We used the AF3 server (Abramson et al. 2024) to predict 3D models for the 44-nt construct and for the 45-nt construct (5′-GCCGUCCGAAGACGGCAUAAACUACGGCACAUUUACUUGUGUUGU-3′). The pseudoknotted 3D model was built with RNAComposer, using default 3D structure elements, from the estimated 2D structure of the 45-nt construct. 2D structures were annotated from the 3D models using BPnet (Roy and Bhattacharyya 2022) and are provided as dot-bracket files in Supplemental File S9. The rendering of the 2D structure was generated using VARNA (Darty et al. 2009).

## Supporting information

S2 csv format

S3 csv format

S1 zip format

S2 zip format

S3 zip format

S5 zip format

S7 zip format

S8 zip format

S9 zip format

S1 csv format

S4 alignment file .sto format

S6 alignment file .sto format

## AUTHOR CONTRIBUTIONS

C.J.L., J.S.K., and Q.V. conceived the study and designed the experiments. C.J.L., N.D., and Q.V. performed the bioinformatic analysis. N.D. generated the 3D models. C.J.L. carried out biochemical and chemical-probing experiments and analyzed these data. A.J. and D.G. performed experiments in plants and analyzed these data. M.A.H., A.N.H., and C.J.L. collected the NMR data. A.N.H., M.A.H., and B.V. analyzed the NMR data. C.J.L. wrote the manuscript with input from all authors. All authors reviewed and edited the manuscript. J.S.K. and Q.V. supervised the research and acquired funding.

## ACKNOWLEDGMENTS

We thank current and former members of the Kieft, Vögeli, Gilmer, and Vicens laboratories for helpful discussions and suggestions, and Dr. J. Belasco (New York University) for the BdRppH expression plasmid. We would also like to acknowledge Dr. Madeline Sherlock for her critical reading and suggestions throughout this project. This work was supported by the National Institute of Allergy and Infectious Diseases of the National Institutes of Health under award R21AI157244 to Q.V. and J.S.K., the French Ministry of Higher Education, Research and Space (ministère de l’enseignement supérieur, de la recherche et de l’espace) to D.G. and A.J., University of Houston start-up funds to Q.V., and NIH grant R35GM156171 to B.V. NMR data were collected at the University of Colorado Anschutz NMR facility, supported by the University of Colorado Cancer Center Support Grant P30 CA046934 and Biomedical Research Support Shared Grant S10 OD025020. The content is solely the responsibility of the authors and does not necessarily represent the official views of the National Institutes of Health.

## Notes

### Competing Interest Statement

The authors have declared no competing interest.

### Summary of Updates

No change from version 1 other than removing the erroneous middle name of the last author.

