## Supplementary material for "Conformational heterogeneity and sequence-specific requirements in a compact plant viral exoribonuclease-resistant RNA": SI

### SUPPLEMENTAL MATERIALS

### SUPPLEMENTAL FIGURES

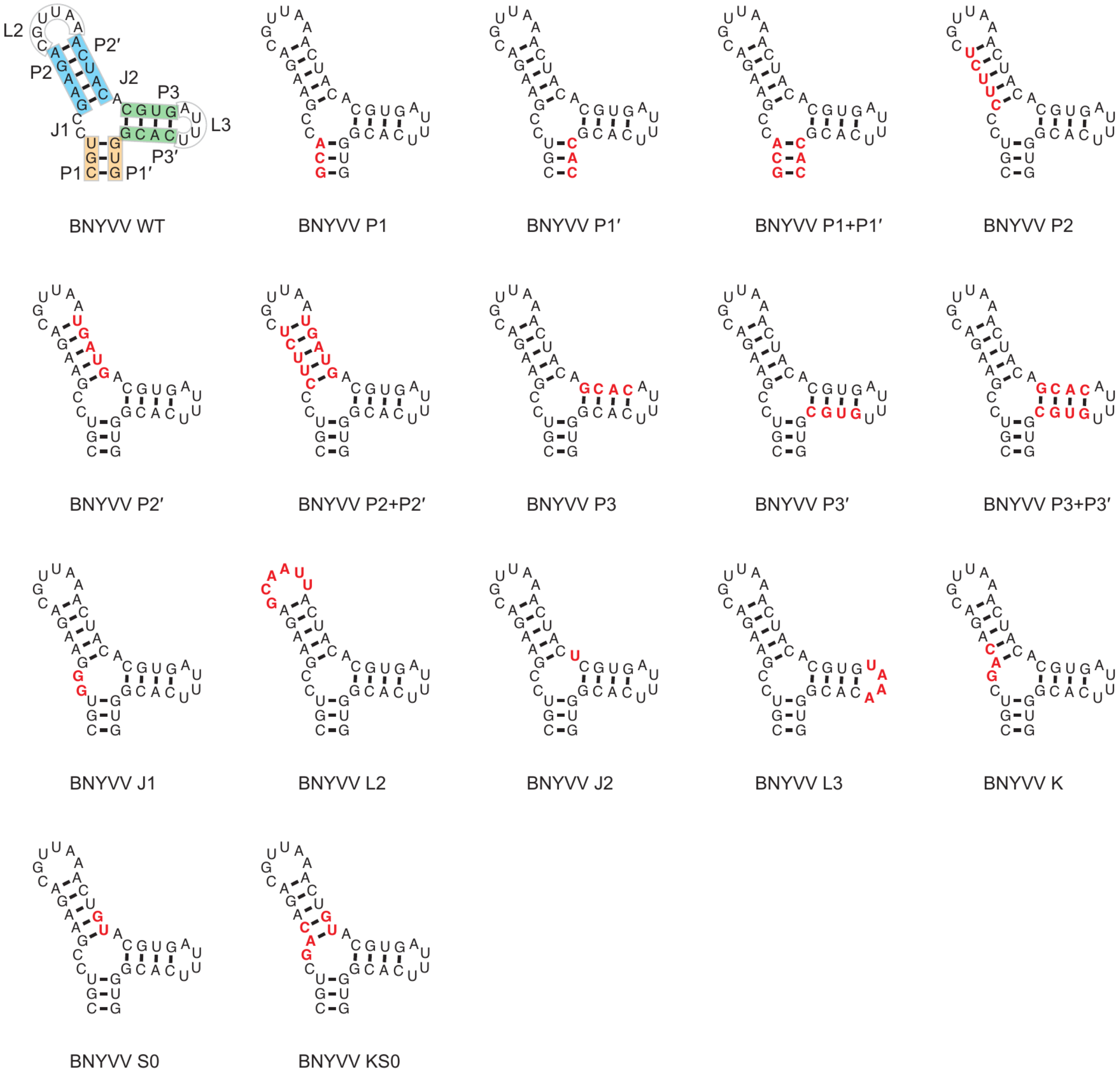


**Supplemental Figure S1.** BNYVV xrRNA mutational constructs. Secondary-structure models of wild-type BNYVV and the mutants tested in Fig. 3. Substituted nucleotides are shown in red. Stem, junction, and loop names correspond to Fig. 3A.

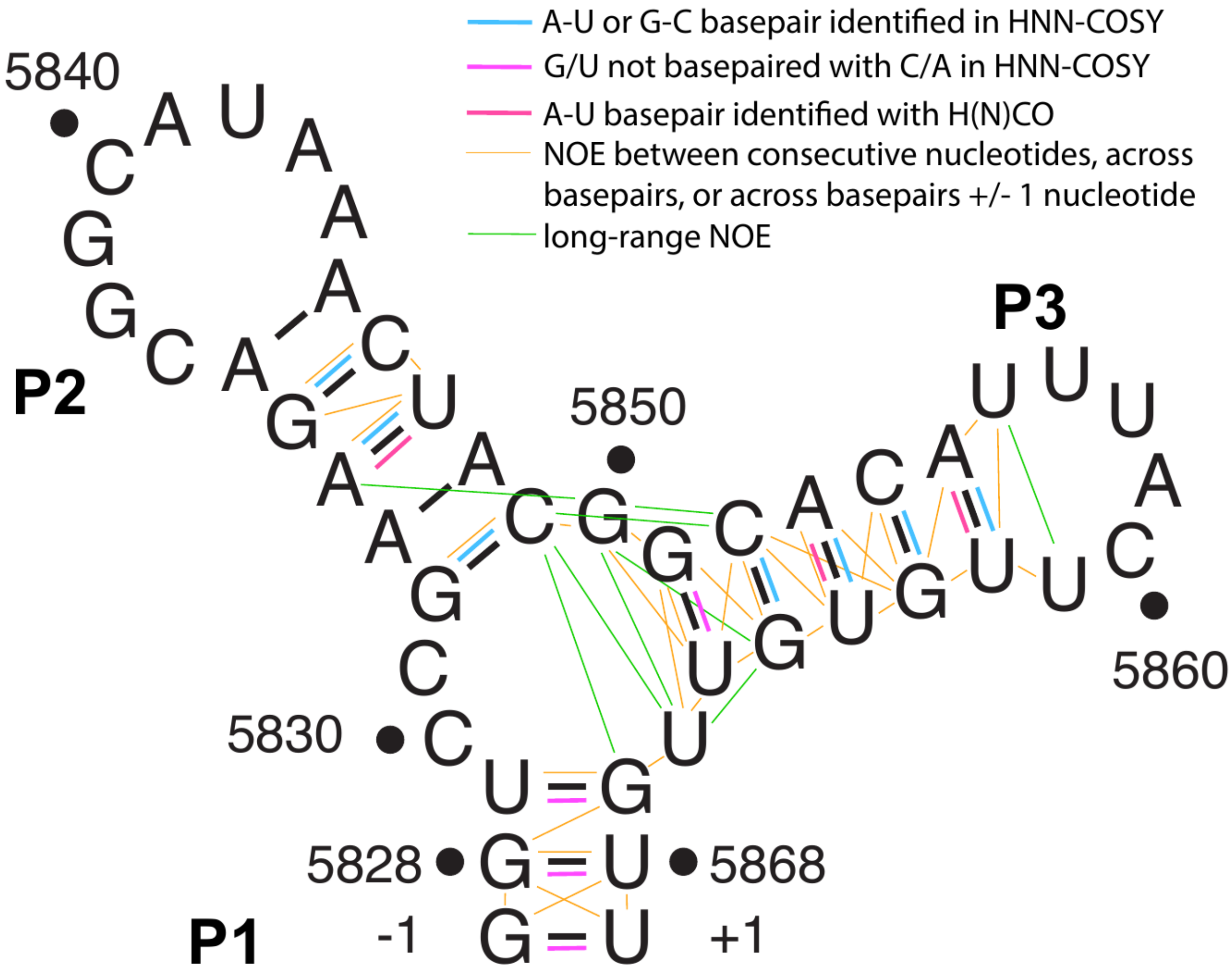


**Supplemental Figure S2.** NMR-derived base-pairing and NOE contacts in the LMMV xrRNA. Contacts are mapped onto the three-way junction model. Blue indicates A-U or G-C pairs identified by HNN-COSY; magenta indicates G/U sites without an assigned C/A correlation in HNN-COSY; pink indicates A-U pairs identified using H(N)CO; orange indicates local NOE connectivities; and green indicates long-range NOEs. The assigned NOE contacts are listed in Supplemental Table S1.

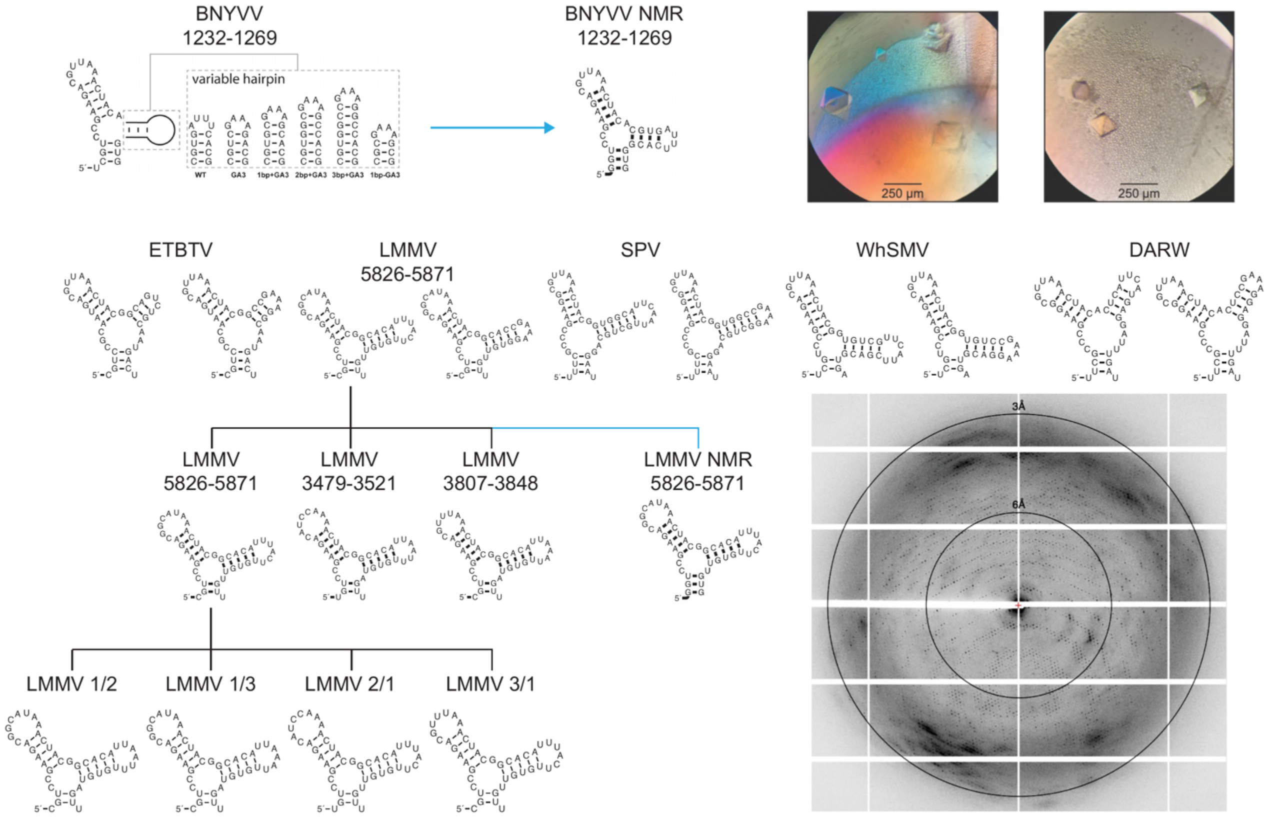


**Supplemental Figure S3.** Class 4 xrRNA constructs tested for crystallization. Secondary-structure models show the tested viral xrRNAs, hairpin replacements, and LMMV chimeras. NMR construct designs are shown for comparison. Representative crystals and a diffraction pattern are shown, with resolution rings at 3 and 6 Å.

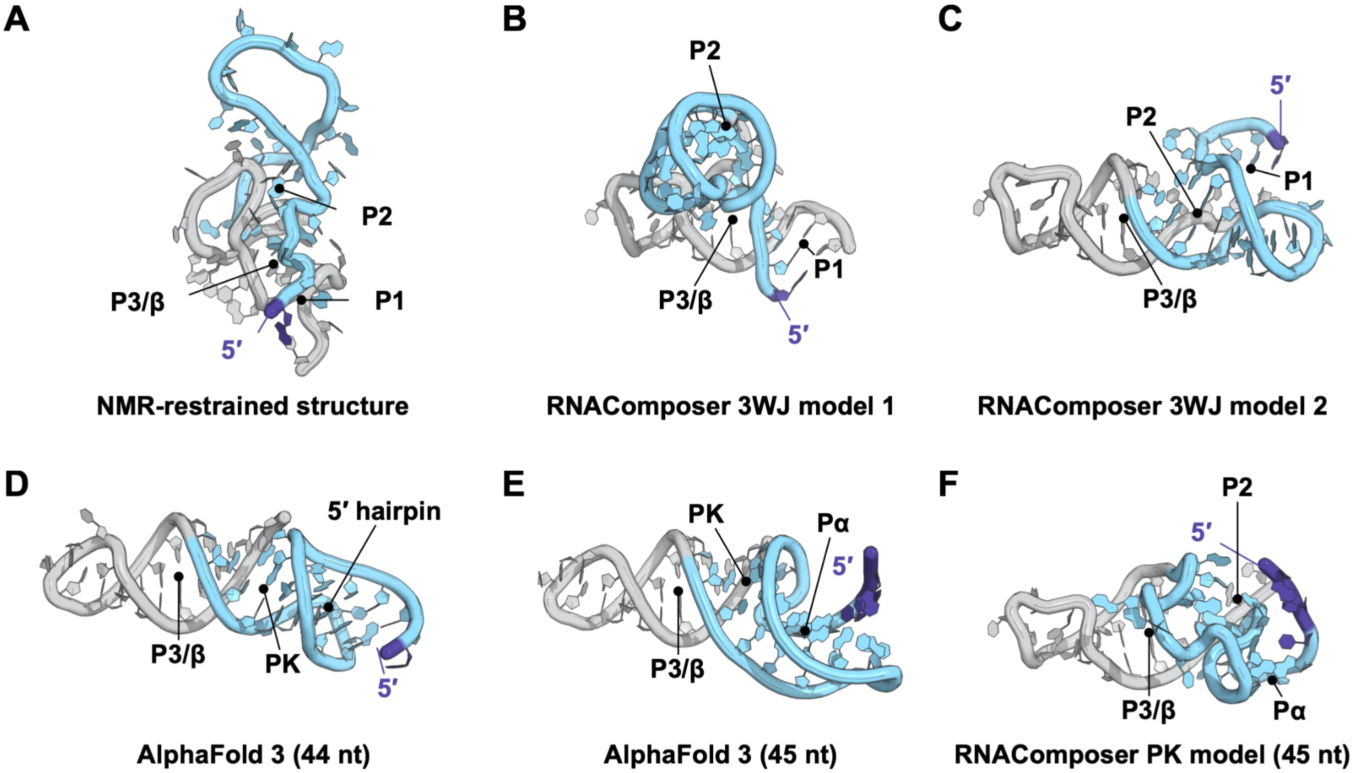


**Supplemental Figure S4.** Three-dimensional models of the LMMV xrRNA. The coremin (G5828–C5849) is shown in light blue and the 5′ end in dark purple. B–F are superposed on P3/β. **A)** The conformer with the lowest target function (model 1 of 5) from the sparsely restrained CYANA calculation described in Methods. **B, C)** RNAComposer models of the 44-nt NMR construct with two different three-way junction (3WJ) conformations (Methods). **D, E)** AlphaFold 3 (AF3) models of the 44-nt (D) and 45-nt (E) constructs. **F)** RNAComposer model of the 45-nt construct containing a pseudoknot (PK; Methods). P1, P2, and P3/β are labeled in the 3WJ models and Pα, P2, and P3/β in the RNAComposer PK model. In the AF3 models, PK marks the pseudoknotted pairs in the GAAG–CUAC region (A5834–U5847 and G5835–C5846 in D; A5834–U5847 in E), and 5′ hairpin marks the first stem-loop of the 44-nt AF3 model. Secondary-structure annotations of all models are provided as dot-bracket files in Supplemental File S9.

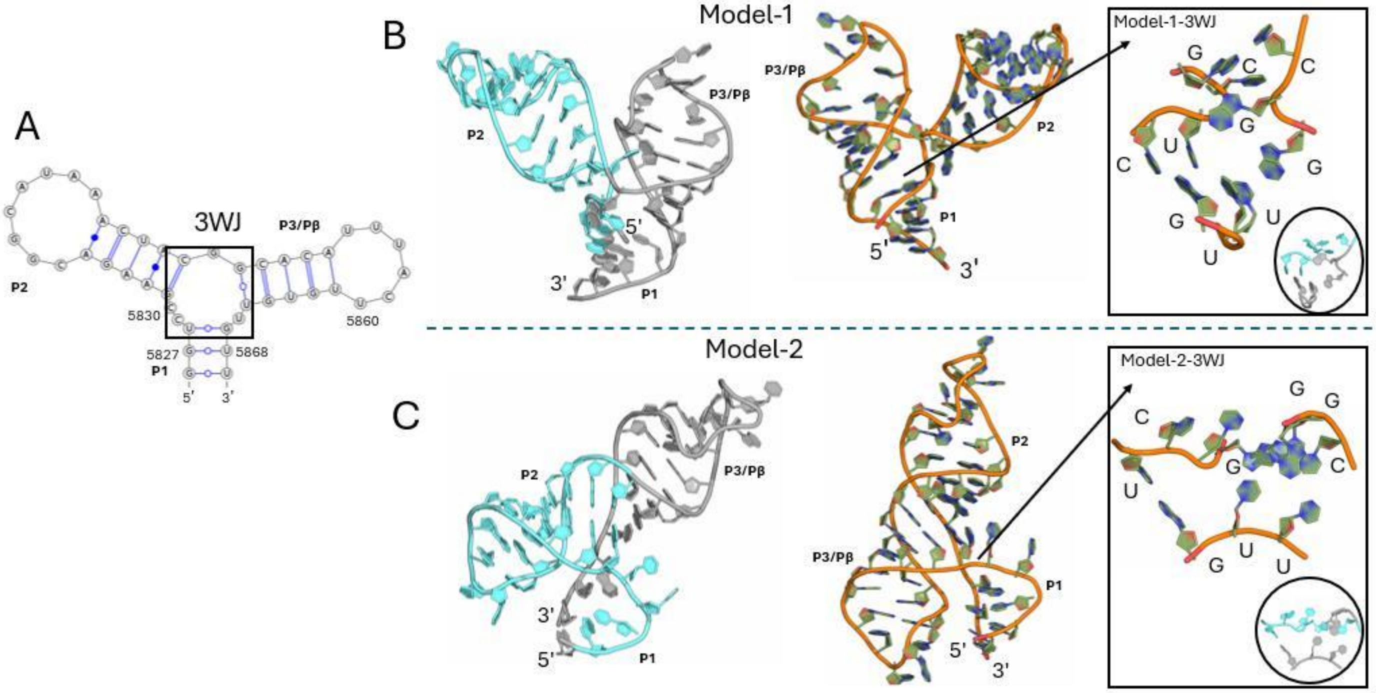


**Supplemental Figure S5.** Details of the RNAComposer 3WJ models in Supplemental Fig. S4B,C. **A)** 2D structure rendering shared by both 3D models (Model-1 and Model-2), highlighting the P1, P2, and P3 helical regions, 5′ and 3′ termini, and the central three-way junction (3WJ, boxed). **B)** Model-1 3D structural representation showing the coremin region in light blue and the rest of the structure in gray (left) and another cartoon rendering with nucleotides colored by element (middle), and a zoomed-in view of the 3WJ core (right). **C)** Model-2 3D structural representation shown in the same layout as in **B**, illustrating an alternative spatial arrangement of the P1-P3 helices and 3WJ conformation.

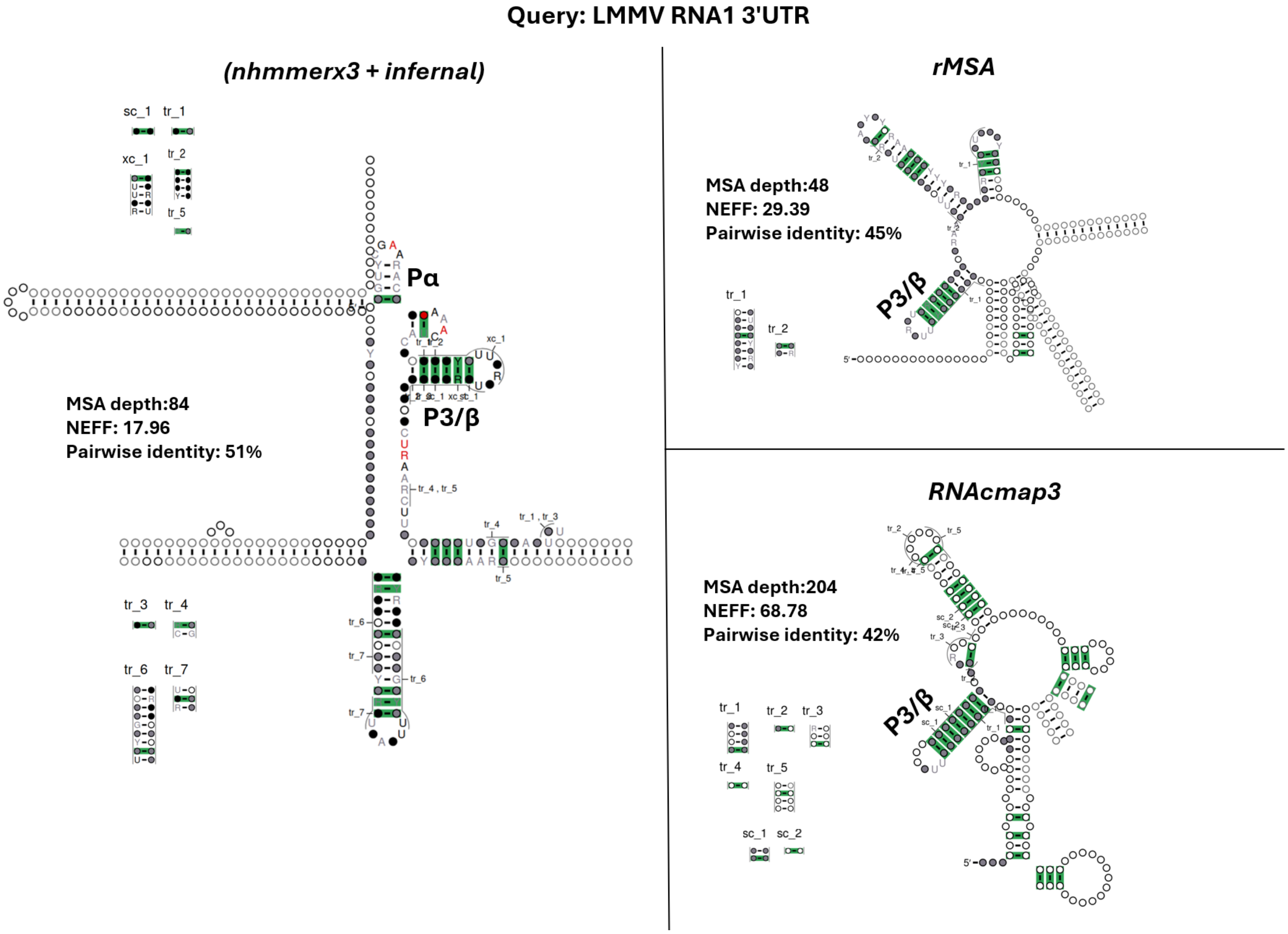


**Supplemental Figure S6.** Extended searches of the LMMV RNA1 3′ UTR. Consensus secondary-structure predictions from alignments generated using iterative nhmmer/Infernal searches (left), rMSA (upper right), and RNAcmap3 (lower right). Green highlighting indicates base pairs with significant R-scape covariation ($E < 0.05$). Alignment depth, effective sequence number (Neff), and average pairwise identity are indicated for each alignment. These are computational predictions and have not been experimentally validated as xrRNAs. The three RNA1 alignments are provided in Supplemental File S8.

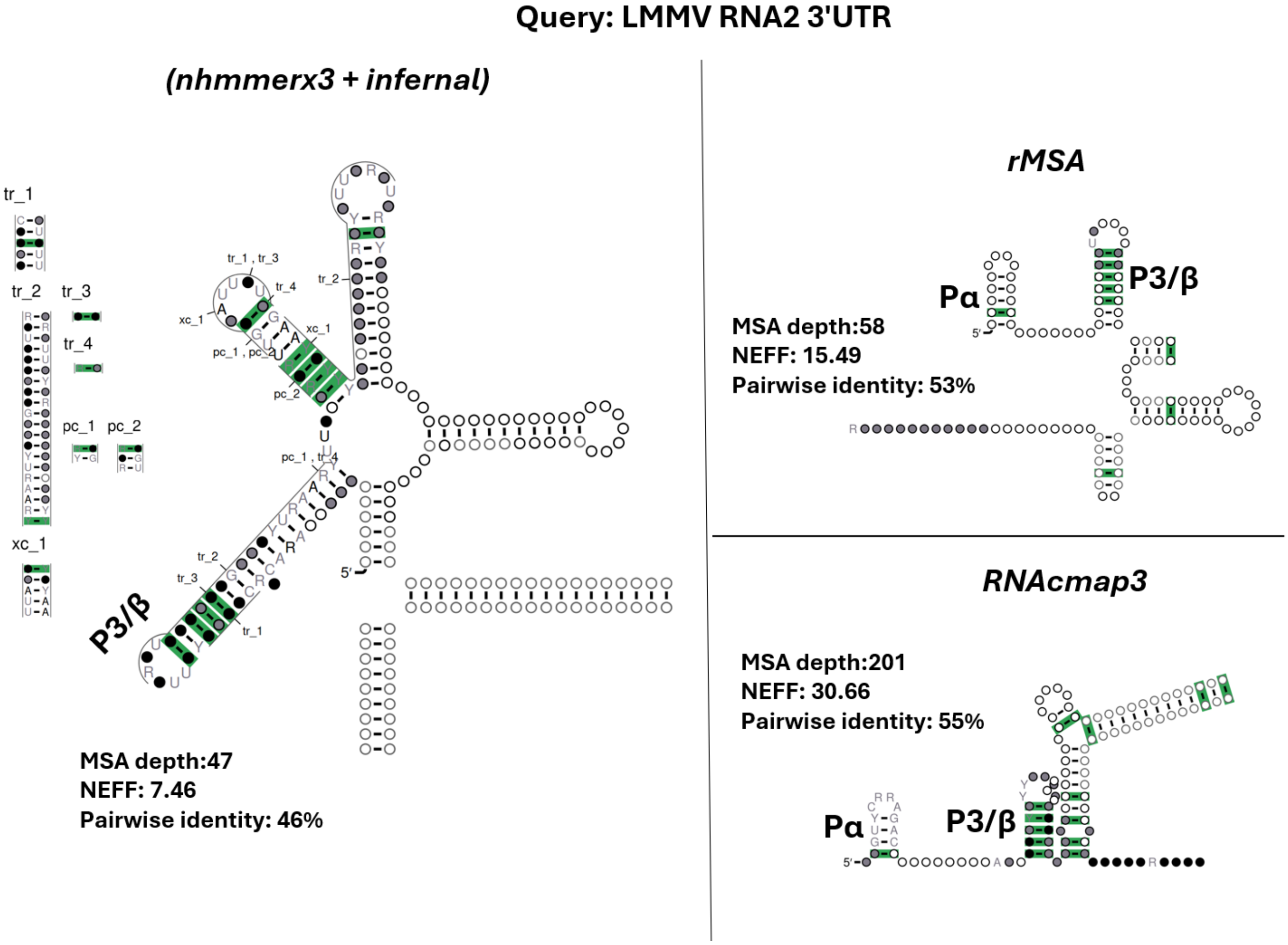


**Supplemental Figure S7.** Extended searches of the LMMV RNA2 3′ UTR. Consensus secondary-structure predictions from alignments generated using iterative nhmmer/Infernal searches (left), rMSA (upper right), and RNAcmap3 (lower right). Green highlighting indicates base pairs with significant R-scape covariation ($E < 0.05$). Alignment depth, effective sequence number (NEFF), and average pairwise identity are indicated for each alignment. These are computational predictions and have not been experimentally validated as xrRNAs. The three RNA2 alignments are provided in Supplemental File S8.

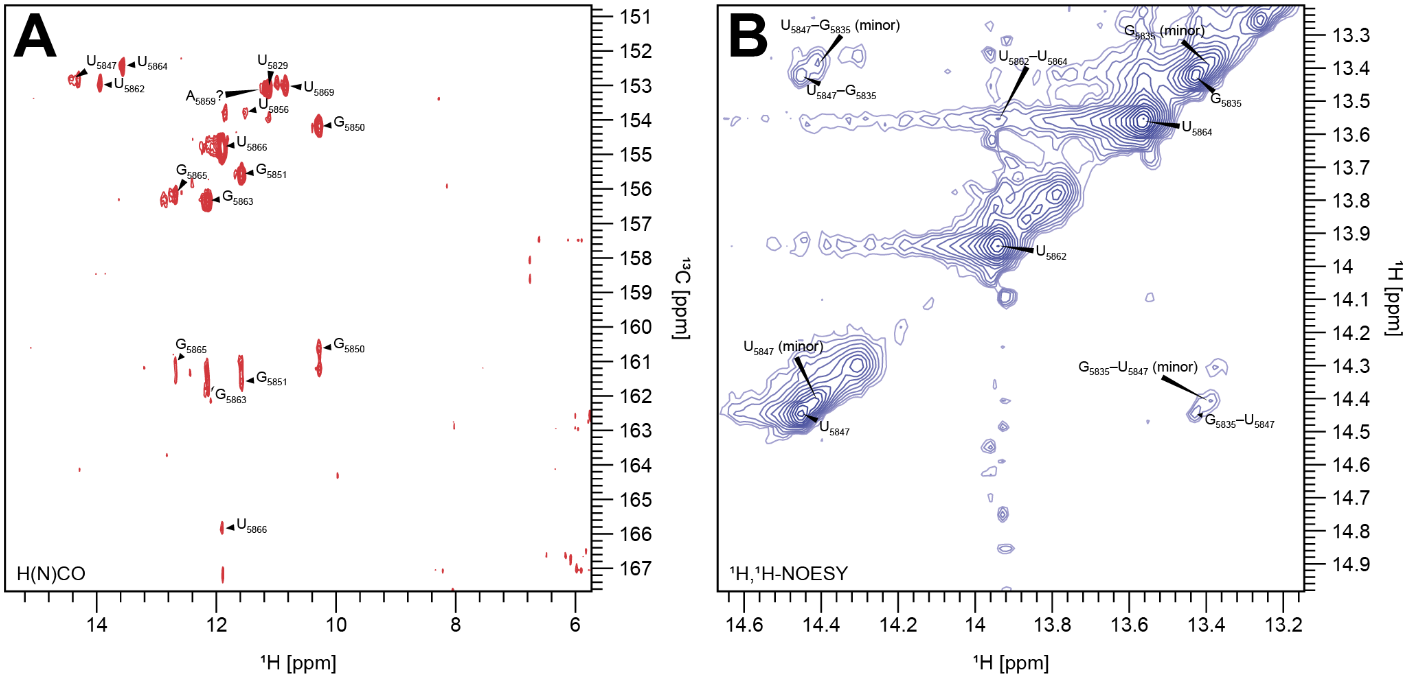


**Supplemental Figure S8.** H(N)CO assignments and slow-exchange minor population of the LMMV xrRNA. **A)** H(N)CO spectrum of uniformly $^{13}C$/$^{15}N$-labeled LMMV RNA correlating imino protons with base carbons. Peaks are labeled with the assigned nucleotide. **B)** Imino region of the $^{1}H$,$^{1}H$-NOESY spectrum (200-ms mixing time) showing diagonal and cross peaks. Peaks labeled "(minor)" are the minor-population components of the split signals. The split signals are consistent with a minor conformation in slow exchange with the dominant state.

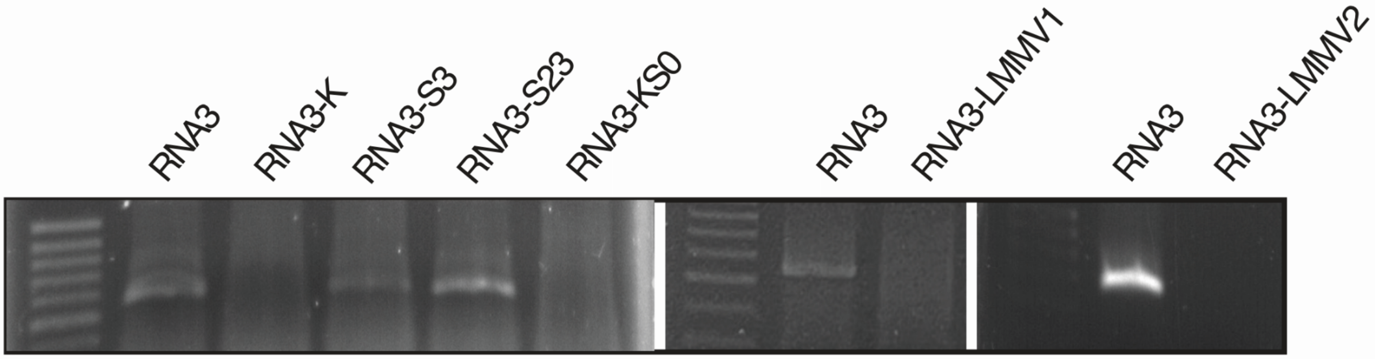


**Supplemental Figure S9.** Accumulation of the ncRNA species in Chenopodium quinoa leaf local lesions. The 5’ RACE experiment allows the detection of ncRNA3 derived from wild-type or modified RNA3. C. quinoa leaves were inoculated with BNYVV RNA 1 + RNA 2 supplemented with wild-type or modified RNA3. Total RNAs were extracted 7 days post inoculation from ten local lesions.

### SUPPLEMENTAL TABLE AND FILE LEGENDS

**Supplemental Table S1.** Assigned NOE contacts in the LMMV xrRNA. Residue, base, and atom identifiers are listed for each contact, grouped by structural region. The construct contains G at genomic position 5827 (C in NC_023016.1).

**Supplemental Table S2.** DNA templates and oligonucleotides used in this study. Construct names, reagent types, sequences written 5′ to 3′, and descriptions are provided.

**Supplemental Table S3.** SHAPE reactivity data for the RNAs shown in Fig. 4. Columns identify the RNA or mutant, nucleotide position and identity, genomic coordinates where assigned, and individual replicate measurements. The data include the flanking sequences present in the probing constructs.

**Supplemental File S1.** Seed alignments used for Class 4 xrRNA searches. The ZIP archive contains separate Stockholm alignments for the three-way junction and two-stem models.

**Supplemental File S2.** Alignments of viral hits from the Class 4 xrRNA searches. The ZIP archive contains separate Stockholm alignments for the three-way junction and two-stem searches.

**Supplemental File S3.** Dereplicated alignments of viral hits from the Class 4 xrRNA searches. The ZIP archive contains separate Stockholm alignments for the three-way junction and two-stem searches.

**Supplemental File S4.** Experimentally validated Class 4 xrRNA alignment in Stockholm format, containing 32 entries representing 27 unique sequences.

**Supplemental File S5.** Alternative PK annotations of the experimentally validated Class 4 xrRNA alignment. The ZIP archive contains Stockholm alignments for the short- and long-register PK models.

**Supplemental File S6.** Comparison of four secondary-structure annotations on a common Class 4 xrRNA alignment: two-stem, three-way junction, short-register PK, and long-register PK. The Stockholm file contains 31 sequences and the corresponding model annotations; it is distinct from the final 32-entry alignment in Supplemental File S4.

**Supplemental File S7.** Covariance models used for Class 4 xrRNA searches. The ZIP archive contains separate Infernal .cm files for the three-way junction and two-stem models.

**Supplemental File S8.** Six multiple sequence alignments from extended searches of the LMMV RNA1 and RNA2 3′ UTRs using iterative nhmmer/Infernal, rMSA, and RNAcmap3. Alignments are provided in Stockholm format within a ZIP archive, grouped by RNA1 and RNA2, and correspond to Supplemental Figs. S6 and S7.

**Supplemental File S9.** Coordinates and secondary-structure annotations of the three-dimensional models in Supplemental Fig. S4B–F. The ZIP archive contains the RNAComposer 3WJ models 1 and 2 (Fig. S4B,C), the AlphaFold 3 models of the 44-nt and 45-nt constructs (Fig. S4D,E; no hydrogens), and the RNAComposer PK model (Fig. S4F) in PDB format, and dot-bracket (.dbn) files with the secondary structure of each model annotated with BPnet; for the 45-nt AlphaFold 3 model a second file gives the annotation without the weak U33–C36 interaction. Residues are numbered from 1 and thus must have 5826 (44-nt models) or 5824 (45-nt models) added for genomic positions.
